# Motional Models of Flexibly-Linked Fab_2_ Antibody Fragment from Long-Range EPR Distance Measurements and X-Ray Solution Scattering

**DOI:** 10.64898/2026.12.10.773129

**Authors:** Karndeep Singh, Thomas Schmidt, Xiaobing Zuo, Christina Bergonzo, Veronika Szalai, Alexander Grishaev

**Affiliations:** Institute for Bioscience and Biotechnology Research, University of Maryland 9600 Gudelsky Drive, Rockville, MD 20850.; Section of Molecular and Structural Biophysics, Laboratory of Chemical Physics National Institute of Diabetes and Digestive and Kidney Diseases, National Institute of Health 31 Center Drive, Bethesda, MD 20892; Chemical and Material Science, X-ray Science Division Argonne National Laboratory 9700 S. Cass Ave, Lemont, IL, 60439; Material Measurement Laboratory National Institute of Standards and Technology 100 Bureau Drive, Gaithersburg, MD 20899; Institute for Bioscience and Biotechnology Research, University of Maryland 9600 Gudelsky Drive, Rockville, MD 20850

**Keywords:** Solution X-ray scattering, molecular dynamics, monoclonal antibody, double electron-electron resonance spectroscopy, structural ensemble

## Abstract

Conformational flexibility plays an important role in biomolecular function, enabling diverse allosteric and regulatory responses mediated through molecular interactions. These effects, particularly pronounced for multi-domain proteins with significant inter-domain flexibility such as monoclonal antibodies, are challenging to experimentally characterize due to the large numbers of requisite model parameters and the limited amount of accessible experimental data. We present the dynamic, solution ensemble of a two-domain Fab_2_ antibody fragment determined via combined direct fits of multiple sets of DEER and SAXS data underpinned by complete experimental cross-validation throughout the model refinement, taking advantage of the synergy between the global structural information from solution scattering and the site-specific restraints from DEER. The fitted ensembles include multiple structural states that cluster into asymmetric extended and compact conformations, highlighting the interplay between the conformational preferences of the linker and the inter-domain interactions. Our approach enables investigation of long-ranged (11 nm to 13 nm inter-label mean distance) and broad (2 nm to 3 nm r.m.s.) distributions that define flexible arrangements in multi-domain proteins such as Fab_2_.

**Teaser:** A multi-pronged approach integrating double electron-electron resonance (DEER), small angle X-ray scattering (SAXS), and computational modeling determined a dynamic, structural ensemble of a monoclonal antibody fragment of two Fab domains connected by a flexible linker (Fab_2_). This project entailed development of multiple novel algorithms that rapidly model SAXS data, directly fit DEER data, and optimize motional model parameters.

## Introduction

Protein dynamics influences allosteric regulation, signal transduction, and immunogenic interactions (*1, 2*). In the case of large, multi-domain proteins (>100 kDa) such as monoclonal antibodies (mAbs), structural plasticity impacts binding of ligands and cell-surface receptors, and our lack of complete understanding of its effects ultimately limits the speed of biotherapeutics development (*3–5*). Pharmacologically, mAbs can be prone to aggregation, which is also associated with unwanted side effects. Quantitative descriptions of mAb structures and dynamics offer a means for better understanding and control of aggregation propensity, thereby reducing manufacturing costs and improving drug engineering and efficacy (*6*). However, accurate characterization of biomolecular flexibility remains a formidable challenge for structural biology due to (I) the scarcity of suitable experimental restraints and (II) the high dimensionality of the space representing the relevant structural variables. Current artificial intelligence (AI) driven protein structure prediction models struggle to capture the dynamics of these biomolecules due to the lack of relevant training data, generating models that resemble the static, ordered protein structures in their training datasets (*7*). Therefore, it is essential to experimentally investigate the flexibility and dynamics of these complex biomolecules to both facilitate development of biotherapeutics and improve structure predictions tools. The major challenge in such applications is the rapid expansion of the number of model parameters without concurrent increase in the total amount of available experimental data. For a mAb composed of 1300 amino acids, construction of a rigorous minimal motional model using variable backbone torsion angles would require 2600-dimensional space, making this problem intractable with any realistic amount of experimental data.

Flexibly linked multi-domain proteins represent attractive targets for the formulation of multimodal approaches to decipher conformational variability. When structures of individual domains are known, the overall model can be reduced to the translational/rotational distribution of the relative domain positions, which lowers the model space dimensionality to 6*(D-1), where D is the number of domains (*2, 8, 9*). For a protein such as mAb, such rigid-subunit modeling lowers the dimensionality of the search space by more than two orders of magnitude. The reduction in dimensionality is naturally complemented by maximizing the types and the amounts of experimental data used for model determination. We previously developed an approach (*10*) combining double electron-electron resonance (DEER) electron paramagnetic resonance (EPR) spectroscopy with solution X-ray scattering (SAXS), where unpaired electron labels were introduced via auxiliary carrier proteins, removing the need for any chemical modification or isotopic labeling of the target. DEER measurements provided site-specific inter-spin distance distributions between the paramagnetic labels, while SAXS data contributed aggregate information on the electron density correlations within the structural ensemble. Our DEER data were collected on samples in which the unlabeled protein of interest was complexed with two deuterated spin-labeled affinity proteins (SLAPs), extending the distance distributions to > 10 nm and making them suitable probes of inter-domain positioning. With this approach, we defined internal motions within the crystallizable region fragment (Fc) domain of the IgG1κ NIST monoclonal antibody reference material (NISTmAb, RM 8671) (*10, 11*). In that case, the short four amino acid sequence connecting the CH2 and CH3 domains within Fc allowed us to focus on the orientational degrees of freedom linking the individual domains, as their translational repositioning within Fc could be neglected.

While our previously developed approach is appropriate for proteins with short inter-domain sequences such as Fc, it proved challenging to apply to multi-domain proteins with longer unstructured linkers that allow for both sizable rotations and translations of the connected domains, such as monoclonal antibodies. Here, we investigate the structure of Fab_2_ (**Fig. 1A**), a construct composed of two antigen-binding fragment (Fab) domains from the NISTmAb connected via a 14 amino acid linker through Cys-Cys disulfide hinge. We take advantage of known interactions of κ light chain Fab domains with protein L (pL) (*12*) to introduce spin labels required for DEER measurements in fixed and known arrangements relative to the Fab domains. We also enhance the information content of SAXS data by recording them for both the Fab_2_ and the 1:2 Fab_2_/pL complex. Extensive domain repositioning in proteins such as Fab_2_ leads to a wide range of potentially viable conformations, creating technical challenges for both computation and experiments. On the computational side, exhaustive exploration of inter-domain conformational space by molecular dynamics (MD) simulations with explicit solvent becomes unrealistic. On the experimental side, accurate modeling of SAXS data with explicit solvent is also prohibitively time-consuming for large numbers (>10^4^) of tested structures, with computation times of minutes per structure even for small (10 kDa to 20 kDa) proteins (*13*). With respect to DEER measurements, Fab_2_’s long inter-domain linkers increase maximum distances between the spin-tagged sites to ≈ 18 nm while also broadening these distributions, leading to the loss of fidelity of regularized distance distribution fits with realistically achievable DEER data. Finally, reconstruction of the six-dimensional translational/rotational inter-domain probability distribution function of Fab_2_ (**Fig. 1B/1C**) requires controls to minimize data over-fitting. Determination of the structural ensemble for a large and flexible protein such as Fab_2_ required finding solutions to all these technical challenges. Thus, we developed a multi-pronged approach that employs (I) a combination of MD sampling with approximate modeling of linker flexibility to maximize the explored conformational space, (II) direct fitting of DEER data to avoid *P(r)* inversion instabilities for long-ranged broad distance distributions, (III) fast modeling of SAXS data to process large input structure ensembles, and (IV) complete experimental cross-validation throughout ensemble refinement to monitor model accuracy and to maximize the utility of each added dataset. Our study reveals multiple structural states of Fab_2_ brought by the interplay between the Fab/Fab domain interactions and the conformational biases imposed by its linker.

**Fig. 1.**
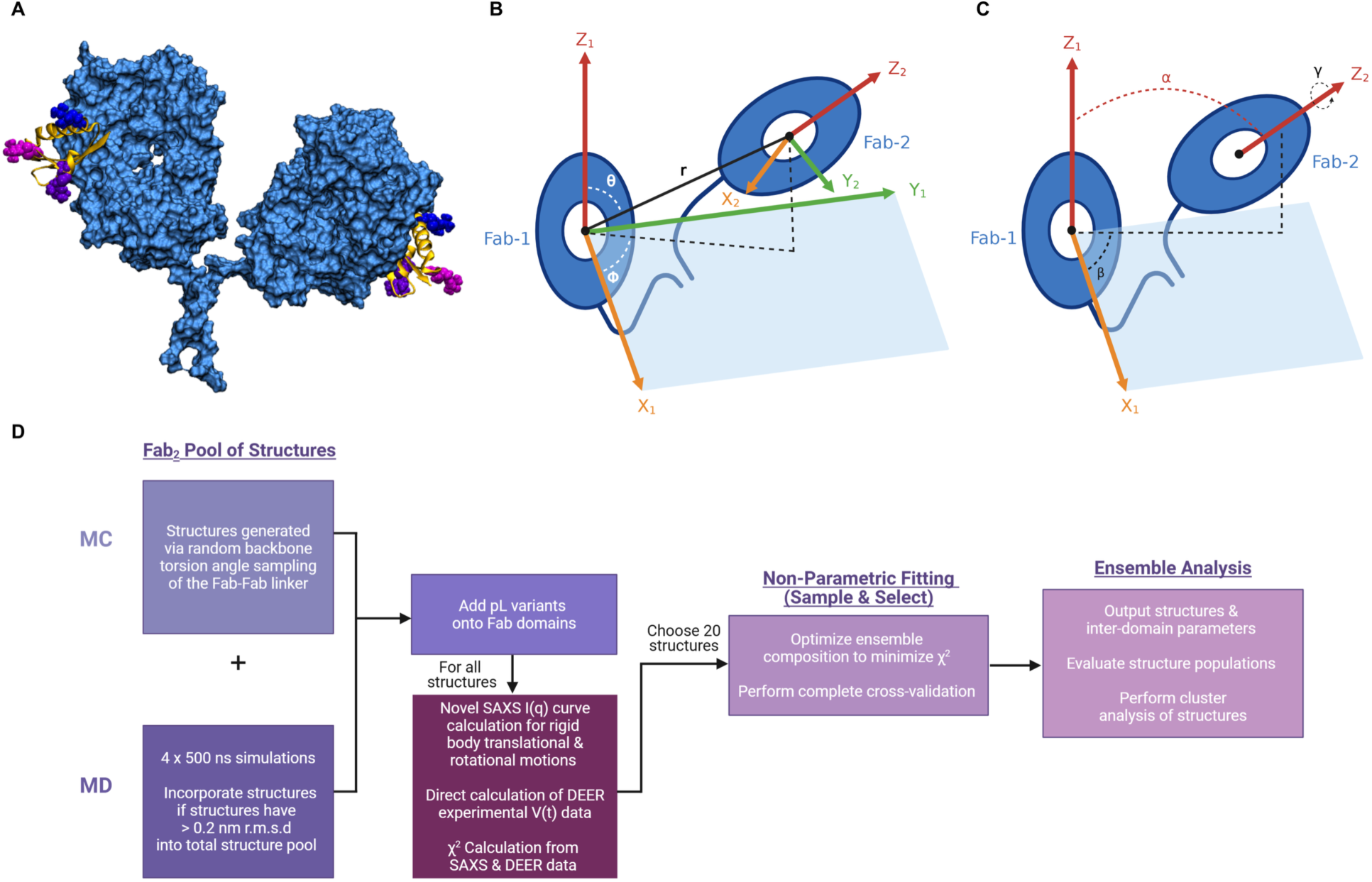
Fab_2_ Schematics. **(A)** Fab_2_ (blue) shown as a surface representation with two pL subunits bound (gold). Three variants of pL (E32C, T53C, and A57C) were used to incorporate an electron spin tag to probe spin/spin distance distributions via DEER (E32C – blue, T53C – pink, and A57C – purple). **(B)** A cartoon schematic of Fab_2_ highlighting the inter-domain translational variables (*r*, *θ*, *ϕ*). The *θ* angle represents the elevation (longitude) of the center of mass of one Fab domain in the fixed coordinate frame of the other Fab whereas *ϕ* represents the corresponding azimuth angle (latitude). **(C)** A cartoon representation of Fab_2_ highlighting the inter-domain orientational variables (*α*, *β*, *γ*). Fab-1 domain is at the coordinate origin and rotated into the principal axes system of its moments of inertia tensor (X_1_/Y_1_/Z_1_), with X_2_/Y_2_/Z_2_ denoting the corresponding the principal axes system for the Fab-2 domain. The *α* and *β* angles are the elevation and the azimuth of the z axis of the Fab-2 domain relative to the coordinate frame of Fab-1. **(D)** Flowchart demonstrating the SAXS and DEER data modeling and fit for generating the Fab_2_ structural ensembles. Figures 1B, 1C, and 1D were created with BioRender (https://BioRender.com/ubfbrs6 and https://BioRender.com/zzs57d2)

## Results

### DEER and SAXS data fits

Protein L (pL) was modified for DEER data collection by perdeuteration and the attachment of nitroxide spin label at one of its surface sites facing into the solvent and away from the Fab/pL binding interface, via three variants – E32C, T53C, and A57C – producing the 1:2 Fab_2_/pL complex [Fab_2_(pL)_2_]. Conventional regularized distance distribution fits of the individual Fab_2_(pL)_2_ DEER datasets revealed major peaks between 11 nm and 14 nm accompanied by shoulders and minor peaks between 5 nm and 10 nm (**Fig. S1**). The shapes of these *P(r)* distributions exhibited significant variation with respect to the analyzed dataset, the functional form of the regularizer, modulation depth restraints, and the use of joint data fits. This variation highlights the challenges of extracting diffuse long-ranged distance distributions with data precision and range achievable for proteins such as Fab_2_ in the absence of visible modulation in the recorded data or a clear separation between the background and the intra-molecular signal. Even if the extracted *P(r)* distributions were entirely accurate, reconstruction of structural ensembles based on them alone would have been ill-posed. Therefore, instead of relying on the *P(r)* functions modeled from the individual DEER datasets, we fit DEER data for all three mutants directly, simultaneously, and in combination with SAXS datasets, with joint fits of the *P(r)* and the DEER background function parameters at every step of model optimization. For every pL mutant, we select a specific DEER dataset that maximizes the improvement in structure accuracy, as measured via complete cross-validation statistics.

Conventional model-free analyses of SAXS data such as Guinier fits, *P(r)* fits, and Kratky plots confirm that Fab_2_ and the Fab_2_(pL)_2_ are non-globular particles, exhibiting both folded components and characteristics of disorder (**Fig. S2**), with apparent gyration radii (*R_gyr_*) and maximum particle dimensions of (4.50 ± 0.05) nm and (15.8 ± 0.6) nm for Fab_2_ and (4.78 ± 0.10) nm and (17.0 ± 1.0) nm for Fab_2_(pL)_2_. Following the Shannon sampling theorem and considering the experimental resolution ranges and fitted maximum particle dimensions, the information contents of these two SAXS datasets correspond to 12 and 20 independent variables, respectively. While readily attainable, the results of such model-free analyses provide little structural insight into the specific conformations sampled by Fab_2_ in solution. Therefore, we fit SAXS data of Fab_2_ and Fab_2_(pL)_2_ directly, employing explicit-solvent modeling from all-atom coordinates to maximize the analyzed *q*-range and data information content, and to minimize the systematic errors in data prediction. Such treatment comes with a steep computational cost that becomes a major limiting factor in model processing. Our methodology for rapid prediction of SAXS data via rotational/translational processing of the inter-domain positions (**SI Methods**) speeds up these calculations by a factor of approximately 2500 with respect to conventional all-atom SAXS data simulation with explicit solvent (*14*), with negligible loss in accuracy (**Fig. S3**). This modeling appears generally applicable considering data precision commonly achievable for biomolecular solution X-ray scattering measurements. In the case of Fab_2_, it results in sub-second processing times per conformation on common central processing units (CPUs), with the time-limiting step independent of the protein size or the extent of the simulated q-range. The faster computing times allow for accurate prediction of SAXS data from the atomic coordinates for up to ≈10^5^ Fab_2_ conformations per day per processor.

The above-noted limitations of inverse SAXS and DEER data analyses stem not just from their operation on one dataset at a time but also from their lack of prior system-specific structural information. Therefore, we build a maximally diverse starting structure ensemble by augmenting MD simulations in explicit solvent with rigid-body Monte Carlo (MC) modeling of inter-domain positions subject to steric clash avoidance and conformational preferences of the interdomain linker residues (**Fig. 1D** and **SI Methods**). The MD-generated ensemble is a discrete distribution, reflecting both the formation of stable conformations due to Fab/Fab domain interactions and the sampling limitations (**Fig. S4**). The MD trajectories sample structures with gyration radii ranging from 3.5 nm to 5.4 nm, forming a bimodal distribution with a minimum at 4.2 nm (**Fig. S5**), suggesting the presence of close associations between the Fab domains. The MC-generated Fab_2_ geometries form a broadly distributed and closely spaced ensemble that covers at least one half of the accessible space around the individual Fab domain (**Fig. S4**). The MC-sampled set exhibits gyration radii varying from 2 nm to 8 nm under a unimodal distribution peaking at 5.4 nm (**Fig. S5**). Given the length of the connecting linker, the two Fab domains are clearly limited in the positions they can adopt relative to one another. When adding two copies of protein L using the crystal structure of the Fab/pL complex (PDB ID: 1HEZ) (*12*) as the template (**SI Methods**), Fab_2_/pL clashes were observed for only 0.1 % of the 9600 MD-sampled Fab_2_ structures and for none of the MC-generated 100000 Fab_2_ geometries, suggesting that the effect of pL binding on the relative domain positioning in Fab_2_ is negligible. The combination of the MD-sampled and MC-sampled Fab_2_ geometries subject to a 0.2 nm backbone root mean-square deviation (r.m.s.d.) proximity cutoff resulted in 9 % of the MD-originating conformations included in the joint starting structure ensemble (**Fig. 1D**).

Fab_2_ structure ensembles were fit to DEER and SAXS datasets via Markov Chain Monte Carlo optimization procedure (**Fig. 1D**) that followed the sample-and-select scheme (*15*), with models from starting 50000-member pools randomly swapped in and out of the trial 20-member ensemble to minimize the combined experimental/model discrepancy for all fitted data. Experimental datasets were added to the active restraints one at a time, starting from SAXS data for Fab_2_, followed by the SAXS data for Fab_2_(pL)_2_, and continuing with the DEER data sets for each individual label, while monitoring the validation statistics for all inactive data.

We selected the highest-precision DEER datasets (**Fig. S6**), one for each of the three pL spin label positions and performed ensemble optimizations with each of the resulting nine datasets used one at a time, in addition to the SAXS data of Fab_2_ and Fab_2_(pL)_2_. We then compared DEER data predicted from the fitted ensembles against the six remaining DEER datasets from the two “inactive” spin labels. Validation statistics shown in **Table S1** allow objective selection of the best-performing DEER dataset for each spin label (**Table S1**, bolded blue highlights), leading to the largest decrease in the validation χ^2^ values, and thus the highest structural accuracy. Fits including combinations of the two best-performing datasets for each DEER label did not produce consistent improvements in the cross-validation statistics and were thus not employed. The DEER datasets selected in this manner were used for all following analyses. The best-performing DEER data appear to track higher precision and longer dipolar evolution time.

The starting structure ensemble does not match the two SAXS datasets while presenting good apparent agreement with the DEER data (**Table S2**, **Fig. S7-S8**), which reflects challenges of simultaneous definition of both the inter-label *P(r)* and the background function with realistically achievable DEER data range and precision for long-ranged and broad inter-spin distance distributions. Structure ensembles fitted to either Fab_2_ or Fab_2_(pL)_2_ SAXS datasets as well as to their combination exhibit *R*_gyr_ clustering into the “compact” and the “extended” states separated by a trough at *R*_gyr_ = 4.68 nm. The shapes of the *R*_gyr_ distributions exhibit some variation depending on the input scattering data, while the presence of the two states and their populations remain consistent (**Fig. S9**). Data validation statistics of the ensembles fitted to subsets of SAXS and DEER data are reported in **Table S2**. Ensembles fitted to either of the two SAXS datasets exhibit improved agreement with the omitted scattering data compared to the initial structure ensemble, indicating an improvement in accuracy as well as lack of impact of bound pL on the Fab_2_ structure. However, cross-validation of the SAXS-fitted ensembles with respect to the DEER data deteriorates with the amount of fitted SAXS data. The addition of DEER restraints for any of the three spin labels to the SAXS restraints improves validation statistics with respect to all remaining inactive DEER datasets. These results highlight challenges in derivation of structure ensembles for flexibly-linked multidomain proteins such as Fab_2_ from SAXS data alone, as well as the value of combining solution scattering with techniques that can provide complementary site-specific restraints, such as DEER. It is remarkable that such effects are observed for DEER data lacking the range necessary for the *P(r)* determination, or even a meaningful fit of the starting structure ensemble.

Final ensemble optimizations with all experimental data were accompanied by complete cross-validation tests, where 100 independent ensemble optimizations were performed with each of the five input DEER and SAXS datasets excluded in turn, with data fit and validation statistics reported in **Table 1**.

**Table 1.** Data fit metrics with all SAXS and DEER data included and leave-one-out cross-validation statistics: means and standard deviations over 100 independent ensemble optimizations.

|  | Fab<sub>2</sub> SAXS | Fab<sub>2</sub>(pL)<sub>2</sub> SAXS | E32C DEER | T53C DEER | A57C DEER |
|---|---|---|---|---|---|
| Fit χ<sup>2</sup> | 1.188<br>±<br>0.009 | 1.099<br>±<br>0.006 | 1.113<br>±<br>0.004 | 1.155<br>±<br>0.005 | 1.089<br>±<br>0.006 |
| Validation χ<sup>2</sup> | 1.316<br>±<br>0.053 | 2.092<br>±<br>0.271 | 1.127<br>±<br>0.012 | 1.197<br>±<br>0.027 | 1.161<br>±<br>0.028 |

Inspection of the final ensembles fitted to all SAXS and DEER reveals variability of the outputs that include structural descriptors (*R*_gyr_, *θ*, *ϕ*, *α*, *β*, *γ*; see **Fig. 1B – 1C**), data fit quality, and DEER inter-spin distance probability distributions. With all input data fit close to the experimental uncertainties (χ^2^ ≈1), best-fit structure distributions are well-balanced with respect to the DEER and SAXS-data. The cross-validation results indicate that the most significant restraint contributions correspond to the SAXS data for Fab_2_ and Fab_2_(pL)_2_ as well as the DEER data for the A57C and the T53C variants, likely tracking data precision. (**Fig. 2**, **Table 1**). To gauge the overall consistency of the best-fitted DEER pair distance distribution functions, sample-and-select fits were performed from two independent random sets of 50000 starting models, confirming their high reproducibility (**Fig. 3**). All three distributions correspond to mean inter-spin distances exceeding 10 nm with standard deviations of 2 nm or higher: (12.8 ± 3.0) nm for E32C, (12.0 ± 2.9) nm for T53C, and (10.7 ± 2.0) nm for A57C. Cross-validation statistics demonstrate that DEER restraints are not trivially satisfiable when used in combination with SAXS, as their inclusion leads to the improvement of structural accuracy.

**Fig. 2.**
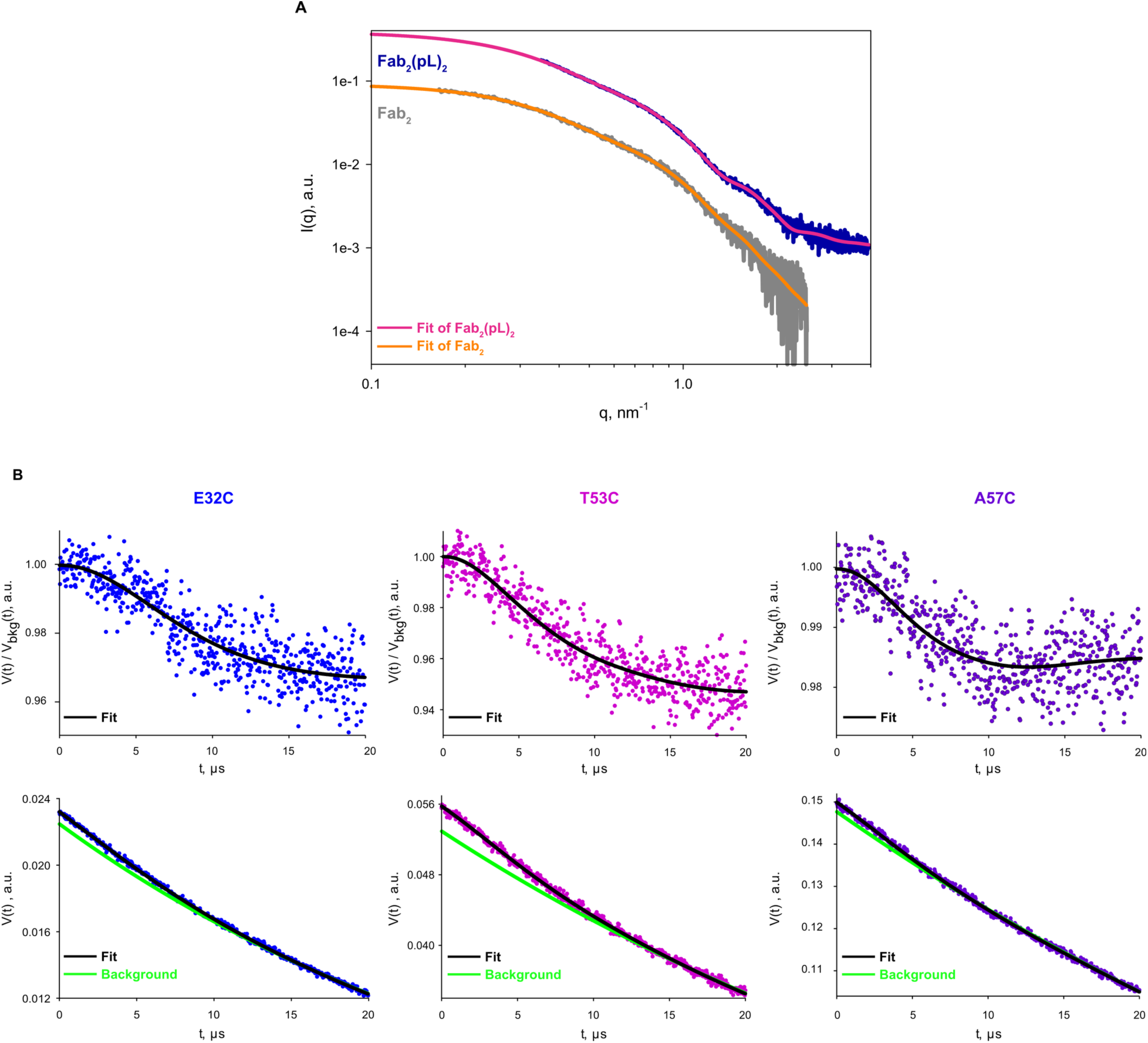
Fab_2_ ensemble fits of the SAXS and DEER data. **(A)** The experimental SAXS data for Fab_2_ and Fab_2_(pL)_2_ are shown in grey and blue, respectively, with the best-fit ensemble-averaged SAXS data in orange and pink, respectively. **(B)** The experimental DEER data for E32C, T53C, and A57C are shown as blue, pink, and purple scatter plots, respectively. The fits of both the intramolecular contributions [*V(t)*/*V*_bkg_(*t*)] and the total signal *V*(*t*) are shown in black with the fitted intermolecular backgrounds in lime green.

**Fig. 3.**
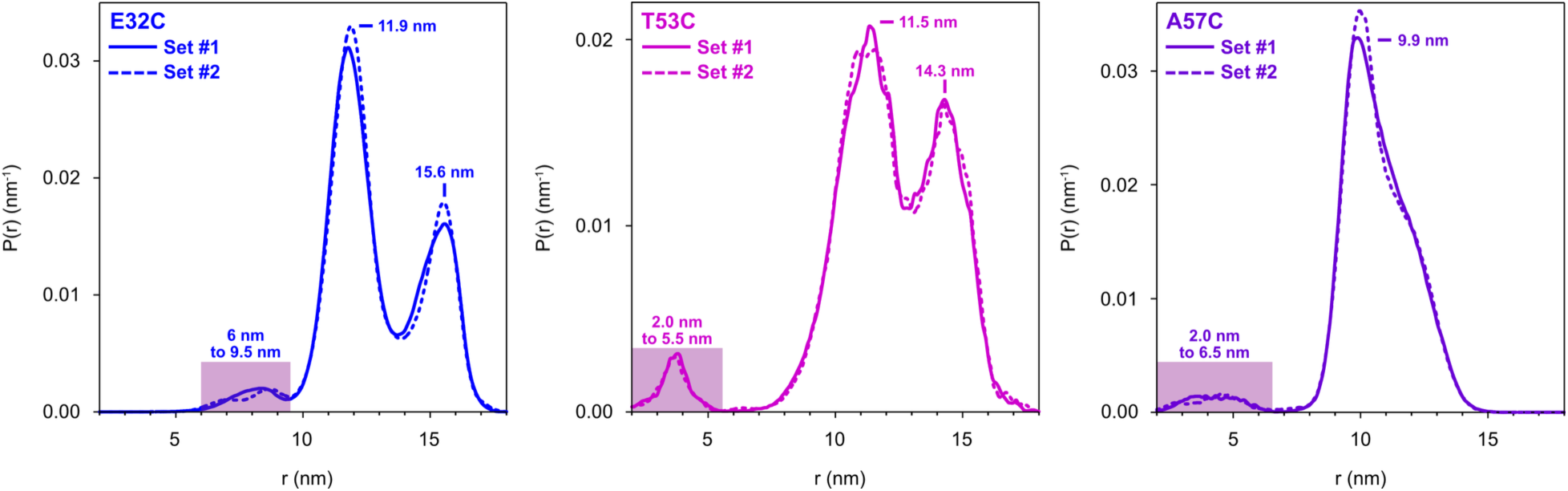
DEER P(r) distributions of Fab_2_. The calculated DEER spin/spin P(r) distributions averaged over 100 independent 20-member best-fit Fab2 ensembles are shown for two independent starting sets of 50000 structures. The transparent purple boxes denote the broad, weakly populated distributions of closer-spaced spins.

The distance distributions obtained via joint fits of the DEER and the SAXS data exhibit some differences with respect to the regularized fits of the individual DEER data sets (**Fig. S1**). These differences reflect limitations of *P(r)* based analyses for long-range diffuse inter-domain distances. However, when combined with SAXS data and prior structural restraints in forward calculations, DEER data provide powerful site-specific restraints on the molecular ensemble.

### Best-fitting ensembles

We analyzed the best-fitting Fab_2_ ensembles over 200 independent sample-and-select optimizations, revealing conformational clusters that were not apparent from either the experimental data or the starting set of models. As the results of each individual fit are variable with respect to the specific conformations selected, the general features that stand out are summarized here by high-level topological descriptors related to size and structural symmetry.

The DEER spin-spin distance distributions for the best-fitting ensembles suggest complex structure of the underlying Fab/Fab positionings (**Fig. 3**). For each of the three variants of pL, the dominant peaks in the spin-spin distance distributions are accompanied by well-defined longer-ranged spin separations as well as broad low-population distributions of closer-spaced spins. Observation of non-zero *P(r)* entries differing by more than 10 nm by itself indicates the presence of multiple conformational states.

Fab_2_ structure ensembles fitted to all SAXS and DEER data correspond to the predicted SAXS-specific gyration radii of (4.52 ± 0.01) nm for Fab_2_ and (4.69 ± 0.01) nm for the Fab_2_(pL)_2_ complex. The analysis of best-fitting inter-domain translational and orientational parameters and the inspection of the corresponding structures confirm the presence of both compact and extended states in each fitted Fab_2_ ensemble with gyration radii of (4.07 ± 0.31) nm and (5.14 ± 0.20) nm, respectively. The compact and extended state populations respectively represent 62 % (n = 2475) and 38 % (n = 1525) of the best-fitting structures, separated by a trough at 4.68 nm gyration radius (**Fig. 4A**). The correlation plots for parameters such as *R*_gyr_ and *α* also support the presence of two populations of structures differing in size (**Fig. 5**). The locations of the center of mass of one Fab domain in the frame of the other Fab exhibit clear preferences in three-dimensional positioning (**Fig. 4B**), with notable differences between the compact and the extended states. These differences extend to both translational and orientational parameters, as *α*, *θ*, and *ϕ* angle distributions all undergo significant changes with the increased separation between the Fab domains (**Fig. S10**).

**Fig. 4.**
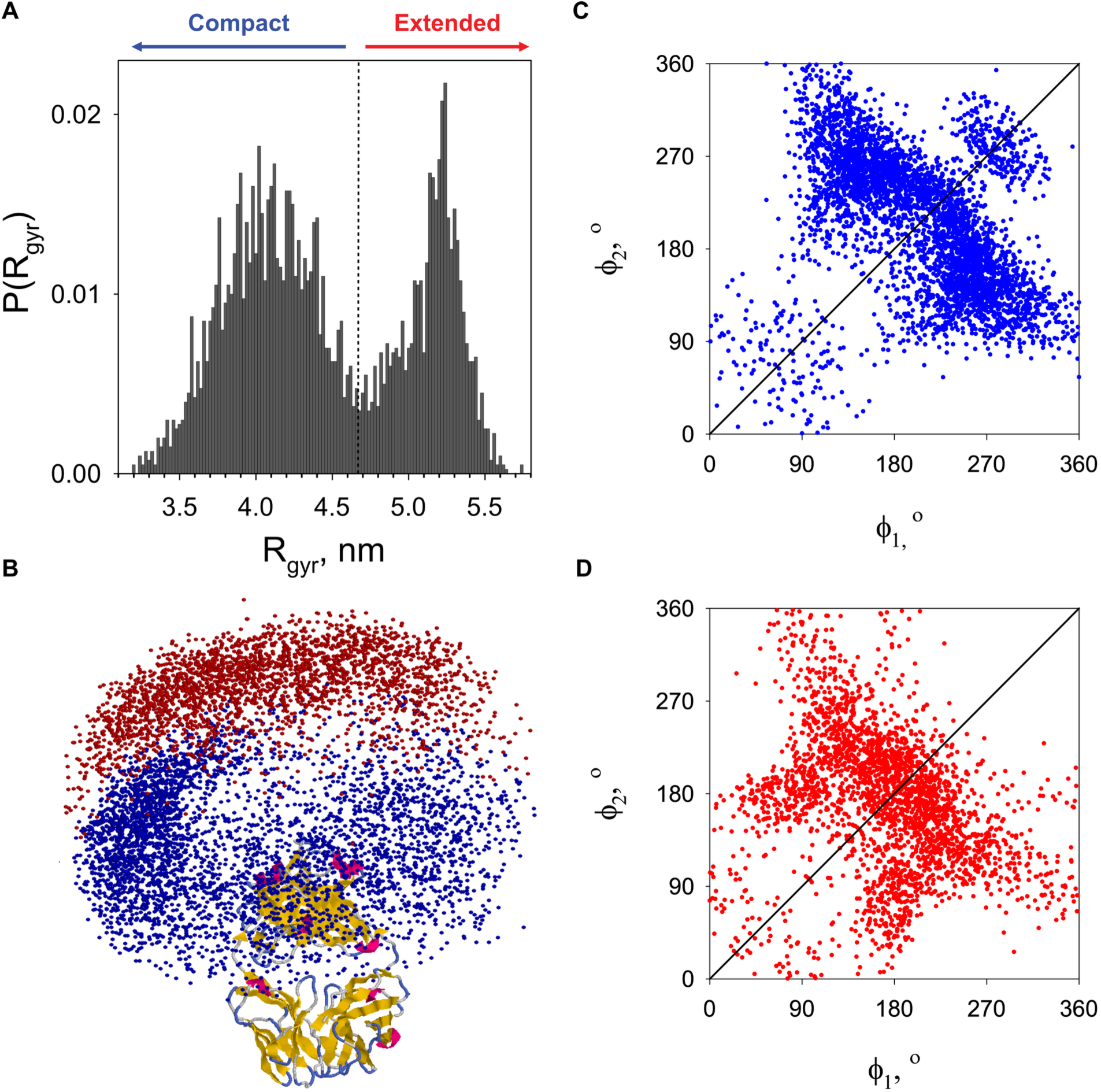
Structural statistics for the best-fitting ensembles of Fab_2_. **(A)** The distribution of the gyration radii showing the separation between the compact and the extended states at 4.65 nm *R*_gyr_. **(B)** The positions of the centers of mass of one Fab domain relative to the other for the compact state (blue) and the extended state (red). **(C)** The correlation plots of the *ϕ* angles for the compact state. **(D)** The correlation plots of the *ϕ* angles for the extended state. Proximity to the *ϕ_1_* = *ϕ_2_* line is consistent with proximity to the C_2_ symmetry.

**Fig. 5.**
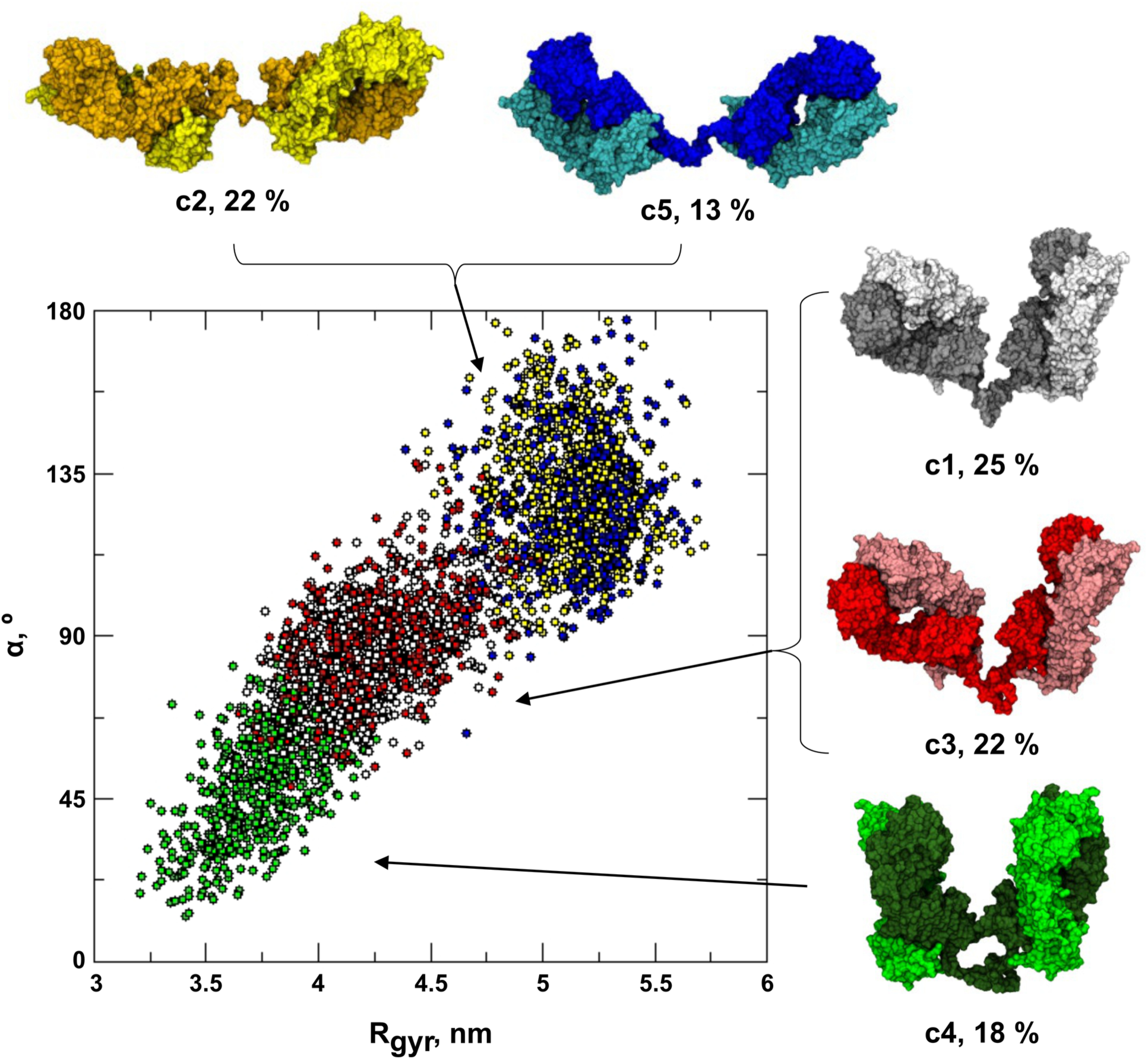
Representative structures from cluster analysis of the best-fitting ensembles of Fab_2_. Heavy chains are denoted by the dark colors whereas the light chains are denoted by the light colors. All five representative structures are shown in surface representation. Colors of each Fab_2_ correspond to points on the *R*_gyr_ (nm) vs alpha (α, °) plot, which is colored by cluster.

The presence of both compact and extended states differing by over 1 nm in their gyration radii, while not apparent from either the conventional analyses such as regularized Fourier transforms or Kratky plots (**Fig. S2**) or the starting structural ensemble dominated by MC-derived models (**Fig. S4**), is supported by both of our SAXS datasets, highlighting the value of prior system-specific structural information in the interpretation of the SAXS data. Separation of the best-fitting ensembles into compact and extended states is also qualitatively consistent with the results of the MD simulations, with a caveat that MD trajectories exhibit lower average values of *R_gyr_* for the two modes of the distribution (3.90 nm and 4.61 nm) and lower value of the *R*_gyr_ trough (4.16 nm) relative to the data fit results, while predicting lower population of the compact state compared to the fit results (30 % *vs*. 62 %, respectively).

The C_2_ symmetry of a given Fab_2_ structure corresponds to the simultaneous equivalence of *θ*_1_ and *θ*_2_, *ϕ*_1_ and *ϕ*_2_, and *β* and *γ* angles when orienting Fab_2_ with respect to one or the other of its two domains. The domain positioning in Fab_2_ is predominantly asymmetric for both the compact and the extended states, as evidenced by the off-diagonal entries in the *ϕ*_1_/*ϕ*_2_ correlation plot (**Fig. 4C/4D**). Using a generous 30° cutoff for simultaneous differences in the *θ*_1_/*θ*_2_, *ϕ*_1_/*ϕ*_2_, and *β/γ* angles as an operational gauge of proximity to the C_2_ symmetry, 94 % of both the extended and the compact states are asymmetric in the best-fit ensembles. The dominant Γ-like or T-like compact asymmetric states (**Fig. 5**) exhibit approximately orthogonal relative positioning of both the long axes and the broad faces of the Fab domains, as well as significant variation in the *α, ϕ,* and *γ* parameters, tracing a wrap-around motion of one Fab domain relative to the other.

Both α and θ angle distributions for the dominant compact state are well captured by fits of a single SAXS dataset (**Fig. S11A/S11C**), indicating relative ease of model discrimination with respect to the longest axes of the Fab domains. On the other hand, a single SAXS dataset is clearly insufficient for azimuthal positioning of the center of mass of one Fab domain in the frame of the other, with the Fab_2_ SAXS-fitted distribution maxima off by 150° and 110° from the values determined against all SAXS and DEER data for the compact and the extended stats, respectively (**Fig. S11E/S11F**). Our SAXS data are therefore insufficiently selective with respect to the rotations around the longest axes of the Fab domains, with the DEER data correcting that deficiency.

To further classify the best-fit ensemble, cluster analysis based on pairwise r.m.s.d. of all backbone heavy atoms was performed using a K-means algorithm, resulting in five clusters. The clustering was repeated 3x. **Table S3** lists the percentage of structures in each cluster and their radii of gyration. All the representative structures are shown in **Fig. 5**. The clusters are split between the extended (2 and 5) and the compact (1, 3, and 4) states. Notably, the representative structures selected for clusters 1 and 3 are only differentiable by the numbering of Fab_2_ residues – that is, they are chemically identical and could be indistinguishable in solution (**Fig. S12**). These two clusters therefore represent the dominant asymmetric conformation for the compact state. Fab domains interact with each other through the heavy chain primarily, though they rotate around the *α* vector significantly (up to 180°). This is apparent in the representative structures of c2 and c5, (**Fig. 5**, yellow and blue).

In summary, our results revealed that Fab_2_ clusters into distinct states that are either extended or compact (**Fig. 6**). Additionally, overlap of all structures in a predicted ensemble illustrate how difficult visual separation can be (**Fig. 6, top**). This underscores why the differentiation between extended and compact structures is not readily discernable from the experimental data alone.

**Fig. 6.**
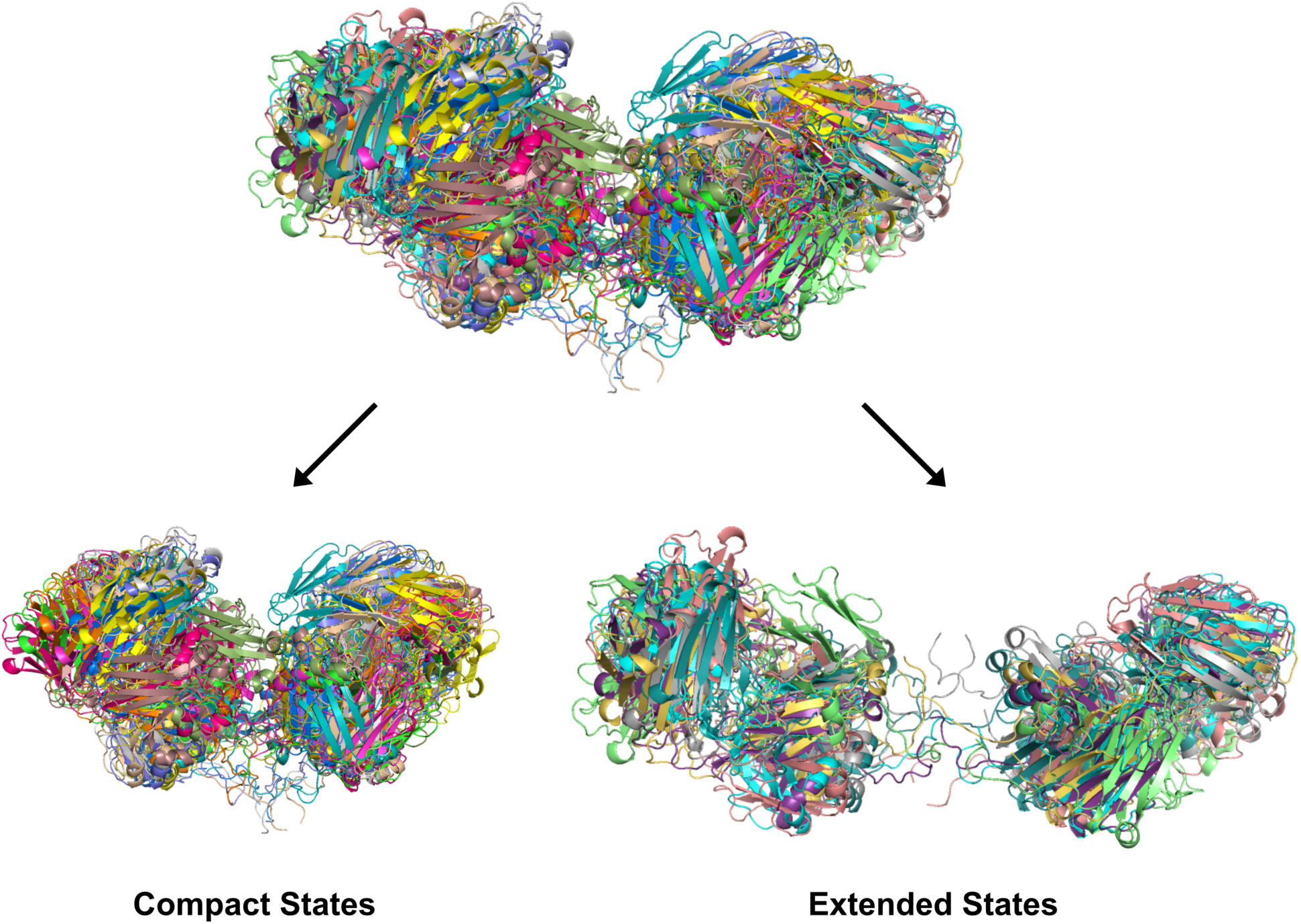
Fab_2_ ensemble. A 20-structure ensemble of Fab_2_ determined by sample-and-select non-parametric fitting of SAXS and DEER data. 20 structures are shown in different colored representations and are overlapped on all atoms, removing the rotational and translational motions.

## Discussion

In this study, we report methodology for determining ensemble conformations of multi-domain proteins and derive a detailed structural ensemble for the Fab_2_ protein fragment from IgG1κ NISTmAb. The observed distinct structural states reflect substantial freedom of inter-domain positionings made possible by the long and flexible 14 amino acid linker connecting the individual Fab domains. Our final model includes flexible and primarily asymmetric inter-domain arrangements in both the compact and the extended states, which implies the possibility of shifting the relative positioning of the Fab domains by changing either the linker sequences or sample conditions (i.e., temperature, excipients, formulation buffer). The predominance of the asymmetric state highlights an intramolecular arrangement that could be relevant in the context of inter-molecular Fab/Fab interactions. Such asymmetric conformations could drive potential mAb-mAb intermolecular interactions, which are believed to be important in both the biological function of antibody-based pharmaceuticals and in mAb aggregation during storage (*6*).

Combinations of SAXS and DEER data have been used to interrogate protein structure before (*16–20*), with most of those cases involving sub-8 nm DEER-observable distances and sharp inter-spin distance distributions. What sets our work apart is (I) operation on broad (r.m.s. distance > 2 nm) and long-ranged (mean distance >10 nm) inter-spin distributions, which are necessary for probing flexible multi-domain proteins, (II) introduction of nitroxide labels via bacterially expressed perdeuterated affinity binders without any modifications to the protein of interest, increasing the applicability to complex systems that traditionally required re-folding and removing the need for any target modifications, and (III) complete experimental cross-validation throughout the entire process of restraint processing, allowing both understanding of the impact of each individual dataset and optimization of their composition.

Our strategy of direct simultaneous fits of multiple sets of DEER *V(t)* and SAXS *I(q)* data via all-atom structure ensembles produces a significantly more detailed model compared to what is commonly achieved with the analyses of individual experimental datasets. In the context of DEER measurements, reliance on *P(r)* as a restraint can introduce both bias and uncertainty for diffuse long-ranged distributions characteristic of inter-domain distances. Consistent extraction of wide (> 2 nm r.m.s.) distance distributions is unrealistic even for average distances significantly below 10 nm (*21*). Even for spin separations in the 2 nm to 5 nm range, *P(r)*-based DEER analyses can result in 9 % to 25 % differences for the extracted mean distances compared to those determined from the corresponding crystal structures (*21*). As dipolar evolution times necessary for distance extraction scale with the cube of the inter-spin distances, direct computation of inter-domain *P(r)* profiles from DEER data will likely remain challenging for large and flexible proteins such as Fab_2_. Therefore, the use of SAXS in combination with the direct fit of the DEER data appears a sensible alternative to restrain the long-range distances. For the SAXS experiments, the most common types of data analysis for large and flexible proteins include regularized *P(r)* fits of the scattering curves, low-resolution reconstructions, Kratky plot analyses, or ensemble fits to single scattering datasets (*22, 23*). The first two approaches are associated with systematic errors stemming from the limited resolution of the scattering data and the multi-conformer nature of the underlying model. Kratky plot analysis is fundamentally qualitative. As we demonstrate here, direct structure ensemble fits to scattering data alone, while improving SAXS-to-SAXS validation statistics, can worsen SAXS-to-DEER validation statistics due to the absence of site-specific information. In contrast, simultaneous fits of multiple SAXS and DEER datasets enhance both the fidelity and the detail of the output model, producing clear changes in the determined ensembles compared to the SAXS-only data fits (**Fig. S11**).

Our approach relies on rigorous all-atom modelling, prior structural constraints, and complementarity between the site-specific distance information from DEER and the global electron density correlation information from SAXS. Our formalism to speed up SAXS data prediction from the atomic coordinates allows rapid exploration of conformational space with rigid-body inter-domain moves, thereby removing one of the major obstacles in scattering-based analysis of flexible systems. Our methodology is extendable to other flexibly linked multi-domain proteins with known binding partners that could be modified for introduction of the electron spin labels. This treatment is immediately applicable to other antibody constructs, building on our prior work reporting the conformational ensemble of the Fc domain of NISTmAb (*10*).

Recent applications of artificial intelligence (AI) driven protein structure prediction take advantage of the extensive public database of experimentally determined models of biomolecules (*24*), which by its construction is almost entirely devoid of information on the molecular flexibility and dynamics. Applications of our approach for definition of solution conformations of flexible multi-domain proteins will provide much-needed models to enable the next generation of AI-based protein structure prediction tools incorporating dynamics and structural plasticity in their outputs.

## Acknowledgements

This research was supported in part by funding from NIST (V.A.S., C.B., A.G.) and NIH (T.S.). Partial support from NIST via award 70NANB21H105 (K.S.) is also acknowledged. Certain commercial equipment, materials, software, or suppliers are identified in this paper to foster understanding. Such identification does not imply recommendation or endorsement by the National Institute of Standards and Technology, nor does it imply that the materials or equipment identified are necessarily the best available for the purpose.

This research was performed on APS beam time award (DOI: https://doi.org/10.46936/APS-188625/60013187) from the Advanced Photon Source, a U.S. Department of Energy (DOE) Office of Science user facility at Argonne National Laboratory, and is based on research supported by the U.S. DOE Office of Science-Basic Energy Sciences, under Contract No. DE-AC02-06CH11357.

## Funding

National Institute of Standards and Technology Award 70NANB21H105 (KS)

National Institute of Standards and Technology (CB, VS, AG)

National Institute of Health (TS)

U.S. Department of Energy Award No. DE-AC02-06CH11357 (XZ)

## Author contributions

Conceptualization: KS, VS, AG

Methodology: KS, TS, XZ, CB, VS, AG

Validation: KS, TS, XZ, CB, VS, AG

Investigation: KS, CB, VS, AG

Visualization: KS, CB, VS, AG

Formal Analysis: KS, TS, XZ, CB, VS, AG

Data Curation: TS, XZ, CB, VS, AG

Software: TS, CB, VS, AG

Supervision: VS, AG

Resources: VS, AG

Project Administration: VS, AG

Writing—original draft: KS, TS, XZ, CB, VS, AG

Writing—review & editing: KS, TS, XZ, CB, VS, AG

## Competing interests

Authors declare that they have no competing interests.

## Data and materials availability

All data are available in the main text or the supplementary materials. Correspondence and material requests should be addressed to Veronika Szalai, Christina Bergonzo, or Alexander Grishaev.

## Notes

### Competing Interest Statement

The authors have declared no competing interest.

## References

1. F. E. Thomasen, K. Lindorff-Larsen, Conformational ensembles of intrinsically disordered proteins and flexible multidomain proteins. Biochem Soc Trans 50, 541–554 (2022).

2. S. Vishwanath, A. G. de Brevern, N. Srinivasan, Same but not alike: Structure, flexibility and energetics of domains in multi-domain proteins are influenced by the presence of other domains. PLoS Comput Biol 14, e1006008 (2018).

3. M. G. Romei, B. Leonard, Z. B. Katz, D. Le, Y. Yang, E. S. Day, C. W. Koo, P. Sharma, J. Bevers Iii, I. Kim, H. Dai, F. Farahi, M. Lin, A. S. Shaw, G. Nakamura, J. T. Sockolosky, G. A. Lazar, i-shaped antibody engineering enables conformational tuning of biotherapeutic receptor agonists. Nature Communications 15, 642 (2024).

4. T. Tarenzi, M. Rigoli, R. Potestio, Communication pathways bridge local and global conformations in an IgG4 antibody. Scientific Reports 11, 23197 (2021).

5. C. M. Orr, H. Fisher, X. Yu, C. H.-T. Chan, Y. Gao, P. J. Duriez, S. G. Booth, I. Elliott, T. Inzhelevskaya, I. Mockridge, C. A. Penfold, A. Wagner, M. J. Glennie, A. L. White, J. W. Essex, A. R. Pearson, M. S. Cragg, I. Tews, Hinge disulfides in human IgG2 CD40 antibodies modulate receptor signaling by regulation of conformation and flexibility. Science Immunology 7, eabm3723 (2022).

6. H. Imamura, S. Honda, Cue to Acid-Induced Long-Range Conformational Changes in an Antibody Preceding Aggregation: The Structural Origins of the Subpeaks in Kratky Plots of Small-Angle X-ray Scattering. International Journal of Molecular Sciences 24, 12042 (2023).

7. M. G. Krokidis, D. E. Koumadorakis, K. Lazaros, O. Ivantsik, T. P. Exarchos, A. G. Vrahatis, S. Kotsiantis, P. Vlamos, AlphaFold3: An Overview of Applications and Performance Insights. Int J Mol Sci 26, (2025).

8. P. Kirubakaran, L. Pfeiferová, K. Boušová, L. Bednarova, V. Obšilová, J. Vondrášek, Artificial proteins as allosteric modulators of PDZ3 and SH3 in two-domain constructs: A computational characterization of novel chimeric proteins. Proteins 84, 1358–1374 (2016).

9. J. Bernal Arroyo, R. Flowers-Cano, A. Carbajal-Dominguez, Exact calculation of the number of degrees of freedom of a rigid body constituted by n particles. *Revista mexicana de física. E*, Publicación de enseñanza, historia y filosofía de la Sociedad Mexicana de Física 55, (2010).

10. V. A. Szalai, C. Bergonzo, R. B. Lyon, Z. Kelman, T. Schmidt, A. Grishaev, Structure and Dynamics of Monoclonal Antibody Domains Using Spins, Scattering, and Simulations. ChemMedChem 20, e202400917 (2025).

11. J. E. Schiel, D. L. Davis, O. V. Borisov, O. Borisov, *State-Of-the-Art and Emerging Technologies for Therapeutic Monoclonal Antibody Characterization Volume 2*. Biopharmaceutical Characterization: The NISTmAb Case Study. (American Chemical Society, 2016).

12. M. Graille, E. A. Stura, N. G. Housden, J. A. Beckingham, S. P. Bottomley, D. Beale, M. J. Taussig, B. J. Sutton, M. G. Gore, J. B. Charbonnier, Complex between Peptostreptococcus magnus protein L and a human antibody reveals structural convergence in the interaction modes of Fab binding proteins. Structure 9, 679–687 (2001).

13. P.-c. Chen, Jochen S. Hub, Validating Solution Ensembles from Molecular Dynamics Simulation by Wide-Angle X-ray Scattering Data. Biophysical Journal 107, 435–447 (2014).

14. A. Grishaev, L. Guo, T. Irving, A. Bax, Improved Fitting of Solution X-ray Scattering Data to Macromolecular Structures and Structural Ensembles by Explicit Water Modeling. Journal of the American Chemical Society 132, 15484–15486 (2010).

15. Y. Chen, S. L. Campbell, N. V. Dokholyan, Deciphering protein dynamics from NMR data using explicit structure sampling and selection. Biophys J 93, 2300–2306 (2007).

16. N. Alonso-García, I. García-Rubio, J. A. Manso, R. M. Buey, H. Urien, A. Sonnenberg, G. Jeschke, J. M. de Pereda, Combination of X-ray crystallography, SAXS and DEER to obtain the structure of the FnIII-3,4 domains of integrin α6β4. Acta Crystallogr D Biol Crystallogr 71, 969–985 (2015).

17. E. Boura, B. Różycki, H. S. Chung, D. Z. Herrick, B. Canagarajah, D. S. Cafiso, W. A. Eaton, G. Hummer, J. H. Hurley, Solution structure of the ESCRT-I and -II supercomplex: implications for membrane budding and scission. Structure 20, 874–886 (2012).

18. G. Dorn, C. Gmeiner, T. de Vries, E. Dedic, M. Novakovic, F. F. Damberger, C. Maris, E. Finol, C. P. Sarnowski, J. Kohlbrecher, T. J. Welsh, S. Bolisetty, R. Mezzenga, R. Aebersold, A. Leitner, M. Yulikov, G. Jeschke, F. H. Allain, Integrative solution structure of PTBP1-IRES complex reveals strong compaction and ordering with residual conformational flexibility. Nat Commun 14, 6429 (2023).

19. A. Bonucci, T. Wang, H. Baroudi, E. Etienne, G. Gerbaud, E. Mileo, G. Parsiegla, T. Yamato, B. Gontero, H. Launay, V. Belle, V. Receveur-Bréchot, Hidden protein disorder: Deciphering the structural organisation and dynamics of a non-canonical CP12 from the diatom Thalassiosira pseudonana. Febs j 292, 5855–5870 (2025).

20. P. L. Ramachandran, J. E. Lovett, P. J. Carl, M. Cammarata, J. H. Lee, Y. O. Jung, H. Ihee, C. R. Timmel, J. J. van Thor, The short-lived signaling state of the photoactive yellow protein photoreceptor revealed by combined structural probes. J Am Chem Soc 133, 9395–9404 (2011).

21. O. Schiemann, C. A. Heubach, D. Abdullin, K. Ackermann, M. Azarkh, E. G. Bagryanskaya, M. Drescher, B. Endeward, J. H. Freed, L. Galazzo, D. Goldfarb, T. Hett, L. Esteban Hofer, L. Fábregas Ibáñez, E. J. Hustedt, S. Kucher, I. Kuprov, J. E. Lovett, A. Meyer, S. Ruthstein, S. Saxena, S. Stoll, C. R. Timmel, M. Di Valentin, H. S. McHaourab, T. F. Prisner, B. E. Bode, E. Bordignon, M. Bennati, G. Jeschke, Benchmark Test and Guidelines for DEER/PELDOR Experiments on Nitroxide-Labeled Biomolecules. J Am Chem Soc 143, 17875–17890 (2021).

22. P. Bernadó, E. Mylonas, M. V. Petoukhov, M. Blackledge, D. I. Svergun, Structural Characterization of Flexible Proteins Using Small-Angle X-ray Scattering. Journal of the American Chemical Society 129, 5656–5664 (2007).

23. G. Tria, H. D. Mertens, M. Kachala, D. I. Svergun, Advanced ensemble modelling of flexible macromolecules using X-ray solution scattering. IUCrJ 2, 207–217 (2015).

24. H. M. Berman, J. Westbrook, Z. Feng, G. Gilliland, T. N. Bhat, H. Weissig, I. N. Shindyalov, P. E. Bourne, The Protein Data Bank. Nucleic Acids Res 28, 235–242 (2000).

