## Supplemental Material for "Motional Models of Flexibly-Linked Fab_2 A_ntibody Fragment from Long-Range EPR Distance Measurements and X-Ray Solution Scattering"

#### Title

[5] IBBR Fellow, V. Szalai*
vszalai@umd.edu
Institute for Bioscience and Biotechnology Research, University of Maryland
9600 Gudelsky Drive, Rockville, MD 20850

### Supplementary Methods

#### General materials and methods

Disclaimer: Certain commercial firms and trade names are identified to specify the usage procedures adequately for reproducibility. Such identification is not intended to imply recommendation or endorsement by the National Institute of Standards and Technology, nor is it intended to imply that related products are necessarily the best available for the purpose.

All chemicals were purchased from commercial suppliers and used as received. $^2H_2O$ (D2O) was 99.8 atom % $^2H$; D-Glucose (1,2,3,4,5,6,6-$D_7$) was 97 atom % $^2H$ to 98 atom % $^2H$; $d^8$ –glycerol, used as a cryoprotectant in DEER samples, was 99 atom % $^2H$; sodium dideuterophosphate and disodium deuterophosphate both were 98 atom % $^2H$. S-(1-oxyl-2,2,5,5-tetramethyl-2,5-dihydro-1H-pyrrol-3-yl)methylmethanesulfonothioate (MTSL) stock solutions were prepared in acetonitrile at a nominal concentration of 200 mmol $L^{-1}$ and stored at -80 °C until use. Commercially-available fused silica sample tubes for EPR spectroscopy had a nominal outer diameter of 3 mm. Protein concentrations were determined by measuring the absorbance at 280 nm ($A_{280}$). The extinction coefficients of the protein L, B1 domain variants and NISTmAb $Fab_2$ were calculated using the Expasy ProtParam tool and are reported in **Table S4** (*25*).

#### Cloning, Expression, and Purification of Protein L Variants

A near-equivalent of the B1 domain of protein L (pL, PBD ID: 1HEZ) (*12*) was used for all solution scattering and DEER measurements. DNA encoding the gene for each pL construct was generated via GenScript in a pET-21a(+) vector and optimized for *Escherichia coli* (*E. coli)* expression. Each pL gene encoded for a N-terminal $(His)_6$ affinity tag. The pL DNAs were transformed into BL21 (DE3) competent *E. coli* cells (NEB), spread onto agar plates containing 100 µg/mL of ampicillin, and grown for 16 h at 37 ºC. Single colonies were used to create small-scale starter cultures (1 mL to 5 mL of lysogeny broth (LB) supplemented with 100 µg/mL of ampicillin) for expression testing and preparation of glycerol stocks. For large-scale protein production, the cells containing the plasmid were grown in LB medium at 37 ºC at 2 x *g* until an optical density at 600 nm ($OD_{600}$) of 0.6 to 1.0 was reached; the cells were induced with 1 mmol $L^{-1}$ isopropyl ß-D-1-thiogalactopyranoside (IPTG) at 20 ºC at 2 x *g* overnight. The cells were harvested by centrifugation at 4 ºC at 6227 x *g* for 20 min, resuspended in lysis buffer (10 mmol $L^{-1}$ Tris base, pH 8.0, 500 mmol $L^{-1}$ NaCl, 10 mmol $L^{-1}$ imidazole, 5 mmol $L^{-1}$ 2-mercaptoethanol, βME), and frozen at -20 ºC prior to protein purification. All protein purification steps were performed at 4 ºC. The frozen cells were thawed, resuspended in lysis buffer, and lysed via an ultrasonic cell disruptor. The cellular lysate was isolated by centrifugation at 18413 x *g* at 4 ºC for 35 min. A nickel-sepharose affinity gravity column (2 mL column bed volume) was equilibrated with lysis buffer (3 to 5 column volumes). The cellular lysate was applied to the gravity column, and the column was washed with 3 column volumes of wash buffer (10 mmol $L^{-1}$ Tris base, pH 8.0, 500 mmol $L^{-1}$ NaCl, 40 mmol $L^{-1}$ imidazole, and 5 mmol $L^{-1}$ βME). The protein was eluted with 7 column volumes (14 mL) of elution buffer (10 mmol $L^{-1}$ Tris base, pH 8.0, 500 mmol $L^{-1}$ NaCl, 250 mmol $L^{-1}$ imidazole, 5 mmol $L^{-1}$ βME). The protein purity of the eluted pL samples (≈ 1.0 mL to 1.5 mL) was determined on 4 % to 20 % Mini-Protean TGX sodium dodecyl sulfate-polyacrylamide gel electrophoresis (SDS-Page, BioRad). The eluted fractions containing pL were combined and concentrated to < 5 mL using ultracentrifugation devices with a molecular mass cutoff of 3 kDa prior to size exclusion chromatography (SEC). The concentrated samples were applied to a Superdex 75 10/300 GL column (Cytiva) on an Amersham Biosciences AKTA FPLC System. The protein was eluted in the following buffer: 20 mmol $L^{-1}$ sodium phosphate, pH 7.5, 200 mmol $L^{-1}$ KCl, containing a glycerol volume fraction of 0.1. The SEC fractions containing pL were combined and concentrated then stored at -80 ºC for long-term storage.

#### Deuterium Labeling of pL Variants

The protocol for deuterium labeling of the pL variants was adapted from Szalai et al (*10*). Briefly, single colonies were used to inoculate small-scale starter cultures (5 mL) of LB supplemented with 100 µg/mL of ampicillin and were grown at 37 ºC with shaking at 2 x *g* overnight. The starter cultures were used to inoculate 25 mL of $D_2O$-containing growth medium and were grown at 37 ºC with shaking at 2 x *g*. Upon reaching an $OD_{600}$ of 0.6 to 1.0, the cultures (25 mL) were used to inoculate 300 mL $D_2O$-containing growth medium. After reaching an $OD_{600}$ of 0.6 to 1.0, the cells were induced with 1 mmol $L^{-1}$ IPTG at 20 ºC and shaken at 2 x *g* overnight. The cells were harvested by centrifugation and the deuterated pL variants were purified following the protocol described in *Cloning, Expression, and Purification of Protein L variants.*

#### Preparation of $Fab_2$ from NISTmAb

Cleavage of the NISTmAb (reference material 8671) (*11*) to generate the $Fab_2$ and individual Fc chains were carried out using the FabRICATOR Fab2 Kit (Genovis). The SDS page gel showing the purification of $Fab_2$ from intact NISTmAb is shown in **Fig. S13**.

#### Site-directed spin-labeling of pL variants

The pL variants were diluted to a target concentration of < 200 µmol $L^{-1}$ to limit dimerization and aggregate formation. The pL samples were incubated in the storage buffer (20 mmol $L^{-1}$ sodium phosphate, pH 7.5, 200 mmol $L^{-1}$ KCl, containing a glycerol volume fraction of 0.1 with the addition of 5 mmol $L^{-1}$ βME) at 4 ºC for 30 min. Solutions were placed on an ultracentrifugal filter device (4 mL volume, molecular weight cutoff of 3 kDa) and washed twice with pL storage buffer without βME by centrifugation at 3488 x *g* for 20 min at 10 ºC. A 10-fold excess of MTSL equivalents over pL was introduced to the sample in the ultracentrifugal filter and the sample was agitated in a rotating mixer (Benchmark RotoTherm Mini) at 25 ºC for 2 h. The samples were covered to limit exposure to light. After incubation, pL samples were centrifuged at 3488 x *g* for 20 min at 10 ºC followed by one wash with storage buffer supplemented with one equivalent of MTSL over protein. The spin-labeled pL samples were concentrated to a final volume of

500 μL to 1000 μL and dialyzed for 16 h at 4 ºC to remove excess free MTSL. The spin-labeling efficiency and concentration of the spin-labeled affinity proteins (SLAP) were determined following the protocol listed under *EPR spectroscopy sample preparation, measurements, and DEER data analysis*.

#### EPR spectroscopy sample preparation, measurements, and DEER data analysis

The concentration of spin-labeled affinity protein (SLAP) was determined from continuous wave (CW) EPR spectroscopy measurements at room temperature on a Bruker E580 EPR instrument operating at 9 GHz and equipped with a high-sensitivity resonator. Samples were placed in calibrated glass capillary tubes (volume = 10 μL) for measurements. A calibration curve was generated through double integration of CW EPR spectra of aqueous 3-carboxyproxyl (3-CP) solutions made by serial dilution of a stock solution. EPR spectra of SLAP stock solutions used to make DEER samples - collected on the same day as data used to generate the calibration curve – were doubly integrated to determine the SLAP concentration. The spin labeling efficiencies calculated as previously described(*10*) ranged from ≈ 40 % to ≈ 63 %, depending on the label position.

All proteins were exchanged into 20 mmol $L^{-1}$ $NaDP_i$, 200 mmol $L^{-1}$ KCl, pD 7.5 using centrifugal filtration devices with appropriate molecular mass cutoffs (3 kDa for pL; 30 kDa for $Fab_2$) following the manufacturer’s instructions. DEER samples were prepared by combining a SLAP (> 95 atom % $^2H$) with $Fab_2$ in a ratio of 2.1 mole equivalents of SLAP to 1.0 mole equivalent of $Fab_2$. The resulting solutions were incubated for 15 min at room temperature before being concentrated on a centrifugal filtration device with a molecular mass cutoff of 30 kDa to a final volume of approximately 20 μL. The concentrated solution of $Fab_2(SLAP)_2$ complex was diluted with $d^8$-glycerol so that samples for DEER measurements contained a final $d^8$-glycerol volume fraction ≥ 0.5. The final concentration of $Fab_2(SLAP)_2$ in DEER samples was kept in the range of 30 μmol $L^{-1}$ to 100 μmol $L^{-1}$. Data were collected on at least three technical replicates of each $Fab_2(SLAP)_2$ sample. DEER data were collected at 50 K on a NIST-built combined pulsed/CW EPR spectrometer(*26*) operating at 34 GHz using a commercial resonator (Bruker QTII), cryostat (Oxford), temperature controller (Oxford), and closed-cycle liquid He system (Bruker/ColdEdge). As described previously(*10*), 4-pulse DEER(*21, 27-29*) employing rectangular pulses and 8-step phase cycling was used for all measurements *(10),(26),(30)*. Separation between the pump and the observer frequencies was 100 MHz for all samples. The delay between the first and the second observer pulses ($\tau_1$) was set to be an integral multiple of the $^2H$ Larmor period, which resulted in $\tau_1$ being between 480 ns and 500 ns. DEER data were analyzed using DEERLab with the compactness criterion applied (*31, 32*). Global analysis (*33, 34*) of DEER data was performed using DEERLab (*35*) with a nonparametric fit (**Fig. S1**).

#### SAXS data collection and analysis

Experimental SAXS data for $Fab_2$ and its complex with two molar equivalents of B1 domain of protein L [$Fab_2(pL)_2$] were acquired at beamline 12-ID-B of the Advanced Photon Source at Argonne National Laboratory. The wavelength $\lambda$ of X-ray radiation was set to 0.0932 nm. Scattering data were collected using an Eiger2 9M detector (DECTRIS LLC). The sample-to-detector distance was set to cover a momentum transfer ($q$) range of 0.04 $nm^{-1}$ to 8.5 $nm^{-1}$, where $q = 4\pi\sin\theta/\lambda$, and $2\theta$ is the scattering angle. To reduce the radiation damage and obtain accurate X-ray scattering background, a fixed quartz capillary flow cell was used for all scattering intensity measurements with a diameter of 1.5 mm and a wall thickness of 10 µm. Two-dimensional SAXS images were recorded every 2 s with an exposure time of 0.5 s to monitor for radiation damage. Thirty to forty frames of SAXS images were collected for each sample and buffer solution. The 2D scattering images were converted to 1D SAXS ($I(q)$ vs. $q$) curves through azimuthal averaging after solid angle correction and normalizing with the intensity of the transmitted X-ray beam, using beamline-provided software. The sample 1D SAXS profiles were averaged, and the corresponding averaged buffer profiles were subtracted prior to the subsequent analyses.

#### SAXS data modeling

Simulation of the SAXS data from atomic coordinates was performed from the complex scattering amplitudes

$$A(\boldsymbol{q}) = \sum_{\boldsymbol{j=1}}^{\boldsymbol{N}} f_j(q) \exp(\boldsymbol{-iqr_j})$$

for the biomolecule, the solvent volume it displaces, and the surface layer of solvent perturbed by its presence. Here, $q = 4\pi \sin(\theta)/\lambda$, is the scattering vector for the scattering angle $2\theta$ and X-ray wavelength $\lambda$, $f_j(q)$ are the X-ray atomic form-factors, and $r_j$ denote the atomic coordinates. Vector $\boldsymbol{q}$ encodes for both its norm $q$ and its inverse-space orientation $\Theta$. Predicted X-ray solution scattering intensities were calculated as uniform averages over all orientations of the $\boldsymbol{q}$ vector for the set of coordinate frames representing the biomolecule and the molecular solvent in its vicinity.

$$I(q) = \langle \left| A_{mol}(\boldsymbol{q}) - A_{displ}(\boldsymbol{q}) + \delta A_{surf}(\boldsymbol{q}) \right|^2 \rangle_{\Theta}$$

Here, $A_{mol}$, $A_{displ}$ and $A_{surf}$ denote the terms corresponding to the biomolecule, the solvent it displaces, and the thin layer of solvent in its vicinity, respectively. Explicit atomistic representation of excluded and surface solvent is used by methods such as WAXSis and AXES, with the latter being used here (*13, 14*). Calculation of the scattering amplitudes was reformulated for the cases when the biomolecule is represented by a collection of rigid domains. In those cases, the overall structure can be encoded via translations and rotations of the molecular geometries for the individual domains:

$$\boldsymbol{r}' = \widehat{\boldsymbol{R}}\boldsymbol{r} + \boldsymbol{t}$$

where $\boldsymbol{R}$ is the rotation matrix and $\boldsymbol{t}$ the translation vector in three dimensions. Master matrices representing the complex scattering amplitudes $A_o(\boldsymbol{q})$ for the molecule, the displaced solvent, and the surface solvent were calculated for each of the $N$ experimental SAXS data points on a grid of $M$ equi-distant $\boldsymbol{q}$-vector orientations $\boldsymbol{\Theta}$, with each protein domain positioned at the origin in a fixed orientation and the solvent-related terms averaged over 50 random samplings of the molecular configurations of the displaced and the surface water molecules (*14*).

$$A_0(\boldsymbol{q}) = \begin{pmatrix} A_0(q_1, \boldsymbol{\Theta}_1) & \cdots & A_0(q_1, \boldsymbol{\Theta}_M) \\ \vdots & \ddots & \vdots \\ A_0(q_N, \boldsymbol{\Theta}_1) & \cdots & A_0(q_N, \boldsymbol{\Theta}_M) \end{pmatrix}$$

These calculations come with a higher computational burden due to their averaging over the solvent degrees of freedom but need to be performed only once. We then take advantage of the fact that the rotation of a set of atomic coordinates $\boldsymbol{r}$ by a matrix $\boldsymbol{R}$ is equivalent, for the purpose of corresponding scattering amplitude calculation, to the inverse rotation of the grid of $\boldsymbol{q}$-vector orientations $\boldsymbol{\Theta}$.

$$\widehat{\boldsymbol{R}}\boldsymbol{r} \Leftrightarrow \widehat{\boldsymbol{R}}^{-1}\boldsymbol{q}$$

Therefore, we apply the inverse rotation to the $\mathbf{q}$ grid, and the problem of $A(\boldsymbol{q})$ re-calculation is reduced to finding an optimal mapping from the original grid $\boldsymbol{q}$ to the rotated grid $\boldsymbol{q}'$. The error of this approximation can be made arbitrary small by decreasing the $\boldsymbol{q}$ vector grid spacing. We use a set of 6600 equi-spaced $\boldsymbol{q}$-vector orientations $\boldsymbol{\Theta}$ generated via a spiral algorithm(*36*), which corresponds to nearest neighbor $\boldsymbol{q}$ vector spacing of 2.7° and results in 0.7° average orientational error for the rotated $\boldsymbol{q}'$ vectors. With the molecular scattering amplitude for the rotated domain $A'(\boldsymbol{q})$ calculated in that manner, application of a $\boldsymbol{r}$ vector translation $\boldsymbol{t}$ is accounted for by a phase shift.

$$A''(\boldsymbol{q}) = \exp(-i\boldsymbol{q}\boldsymbol{t})\, A'(\boldsymbol{q})$$

Therefore, we calculate SAXS data for an arbitrary arrangement of Fab domains in $Fab_2$ by (I) positioning one of the Fab domains at the origin, (II) computing the master matrices of the scattering amplitudes, (III) subjecting those matrices to the appropriate rotation in the inverse space, (IV) finding an optimal mapping between the original and the rotated $\boldsymbol{q}$ vector orientation grids, (V) applying the phase shift due to the translation, and finally (VI) recombining the master scattering amplitudes for the fixed Fab domain at the origin with the rotation- and translation-processed scattering amplitudes for the other Fab domain. This process is then rapidly cycled over the input inter-domain arrangements.

#### DEER data modeling

At each step of structure ensemble optimization, experimental $V(t)$ data from DEER are fit with the trial ensemble-averaged spin-spin $P(r)$ distributions. Our modeling follows the common treatment of $V(t)$ data as the integral transform of the underlying $P(r)$ distribution over the $K(t,r)$ kernel (*37*):

$$V(t) = \int\limits_0^\infty K(t,r)P(r)dr$$

The latter represents the combination of the inter-molecular background signal $V_{bkg}(t)$ and the intra-molecular contribution $K_o(t,r)$,

$$K(t,r) = [1 - \lambda_{DEER} + \lambda_{DEER}K_o(t,r)]V_{bkg}(t)$$

Here, $\lambda_{DEER}$ is the DEER modulation depth, the background is represented by an exponential function,

$$V_{bkg}(t) = V_o exp(-kt)$$

and the intra-molecular signal is computed as an integral transform:

$$K_o(t,r) = \int\limits_0^1 cos[(1 - 3cos^2\theta)Dr^{-3}t]dcos\theta$$

where

$$D = \frac{\mu_o g_e^2 \mu_B^2}{4\pi\hbar r^3}$$

is the coupling constant between the unpaired electrons in the two labels at a distance $(r)$. $\mu_o$ denotes the magnetic permeability of the vacuum, $g_e$ is the free electron g-factor,

$\mu_B$ is the Bohr magneton, and $\hbar$ is the reduced Planck constant. The master matrix of intramolecular signals of $K_o(t,r)$ is calculated once for all values of the experimental DEER dipolar evolution times and all inter-spin distances up to 20 nm on a 0.1 nm grid. The DEER data are then fit by Powell optimization of the values of $\lambda_{DEER}$, $k$, and $V_o$ for a given trial $P(r)$ distribution, with the quality of the fit calculated as the $\chi^2$ statistics over all the experimental DEER data points. The DEER data uncertainty is calculated as the average standard deviation over all sequential data point triplets for the real and imaginary data channels.

#### Molecular Dynamics simulations of $Fab_2$

$Fab_2$ domain positioning was investigated via MD simulations. The mAb8671.pdb file(*38*) was used and residues of the heavy chains after Chain H residue G239 and Chain L residue G239 were deleted, keeping Chains M and V intact. The Amber ff14SB protein force field was used with the SPC/E water model (*39, 40*). The Joung/Cheatham monovalent ion parameters were used for neutralizing the charge of the $Fab_2$ molecule with 10 $Cl^-$ ions, as well as adding a 100 mmol/L KCl salt concentration (*41*). To ensure an adequate buffer between the $Fab_2$ domains which were expected to move further away from each other than their initial conformations once Fc was deleted, the system was solvated using a 3.5 nm buffer between the solute and the edge of the rectangular periodic box. This led to a 17.3 nm by 18.9 nm by 18.7 nm box, requiring 180070 water molecules, 368 $K^+$ ions and 368 $Cl^-$ ions to reach 100 mmol $L^{-1}$ salt concentration. The ions were randomized four different times using different random number seeds, allowing no less than 0.6 nm between the ions and the solute and 0.4 nm between ions. Equilibration of each of the four copies was carried out using previously published protocols (*42*). The production dynamics were performed using Amber22(*43*) GPU-enabled PMEMD (*44*). Four 500 ns simulations were run in a canonical (NVT ensemble). SHAKE was used to constrain bonds to hydrogen and hydrogen mass repartitioning(*45*) was used to redistribute the masses of heavy atoms to the hydrogens bound to them, leaving a mass of 3.024 Da on each hydrogen and allowing a integration timestep of 4 fs (*46*). A Langevin(*47*) thermostat with a collision frequency of 2 $ps^{-1}$ was used to control temperature, with the random number seed set to -1 to avoid synchronization artifacts (*48*). Default particle mesh Ewald(*49*) settings were used, with a direct space cutoff of 0.9 nm. The trajectories were saved every 100 ps, were processed using Cpptraj(*50*) and visualized using VMD (*51*).

#### Monte Carlo sampling of $Fab_2$ geometries

Sampling of the rigid-body motions in $Fab_2$ was also performed while keeping the individual Fab domains fixed to the atomic coordinates of the NISTmAb Fab crystal structure (PDB ID: 5K8A, chains A&B) and connecting them via MD-derived inter-domain linkers (*52*). The relative positioning of the two Fab domains in $Fab_2$ was then varied via Monte Carlo (MC) sampling of amino acid-specific distributions of the backbone torsion angles extracted from a database of high-resolution crystal structures (*53*). 100000 conformations were generated by applying such random samplings to residues 223 to

229 of the two heavy chains while excluding geometries where any N, $C^{\alpha}$, C, O, or $C^{\beta}$ of any non-neighboring amino acids were closer than 0.25 nm.

#### DEER and SAXS data fits with $Fab_2$ and $Fab_2(pL)_2$ structure ensembles

Structures of $Fab_2$ generated via MD and MC samplings (9600 and 100000 in total, respectively) were combined into a single set by sequentially adding the MD structures to the MC set if the former differed by no less than 0.2 nm backbone r.m.s.d. from all members of the set they were being added to.

The resulting combined structure set was processed by associating each of the Fab domains with a 3D vector frame positioned at its center of mass with the axes defined by the eigenvectors of its moments of inertia tensor. The eigenvectors were sorted by the magnitudes of their associated eigenvalues, which resulted in ***z*** and ***x*** axes aligned with the longest and the shortest dimensions of the Fab domain. With one of the Fab domains (Fab-1) rotated into the frame of its moments of inertia tensor following the subtraction of its center of mass coordinates, the position of the second Fab domain (Fab-2) was associated with the $(x_c, y_c, z_c)$ coordinates of its center of mass and the $(\alpha, \beta, \gamma,)$ triplet of the angles defining its orientation relative to the Fab-1 domain at the origin. The $\alpha$ and $\beta$ angles denote the polar coordinates of the z-axis of the Fab-2 domain in the coordinate frame of the Fab-1 domain at the origin and $\gamma$ is the $z_1$-$o_1$-$z_2$-$x_2$ torsion angle.

The $Fab_2(pL)_2$ structures were generated from the corresponding $Fab_2$ models by minimizing the coordinate r.m.s.d. between the backbone heavy atoms of residues 5 to 24 in the crystal structure of the Fab/pL complex (PDB ID: 1HEZ) (*12*) and the corresponding residues in the two Fab domains within the $Fab_2$ model.

Input $Fab_2$ ensembles were used to best-fit the experimental data including DEER $V(t)$ curves from three labels employed (E32C, T53C, and A57C) and the SAXS data from $Fab_2$ and $Fab_2(pL)_2$ constructs with the overall model fitness calculated as the sum of the individual $\chi^2$ measures over the 5 fitted data sets. The accuracy of the final best-fitted models was evaluated by complete leave-one-out cross-validation, where each of the five fitted data sets was removed from the total fit function while monitoring the agreement between the predicted and the measured data for the omitted data set. Model fitting was done via a sample-and select scheme, in which the composition of a 20-member ensemble was optimized without any restraints on the selected structures, including allowance for multiple instances of the same model. Data fits and structural statistics were accumulated over 100 independent model optimizations from random starting seeds.

### Supplemental Figures

Fits to individual traces - $Fab_2(pL\text{-}E32C)_2$

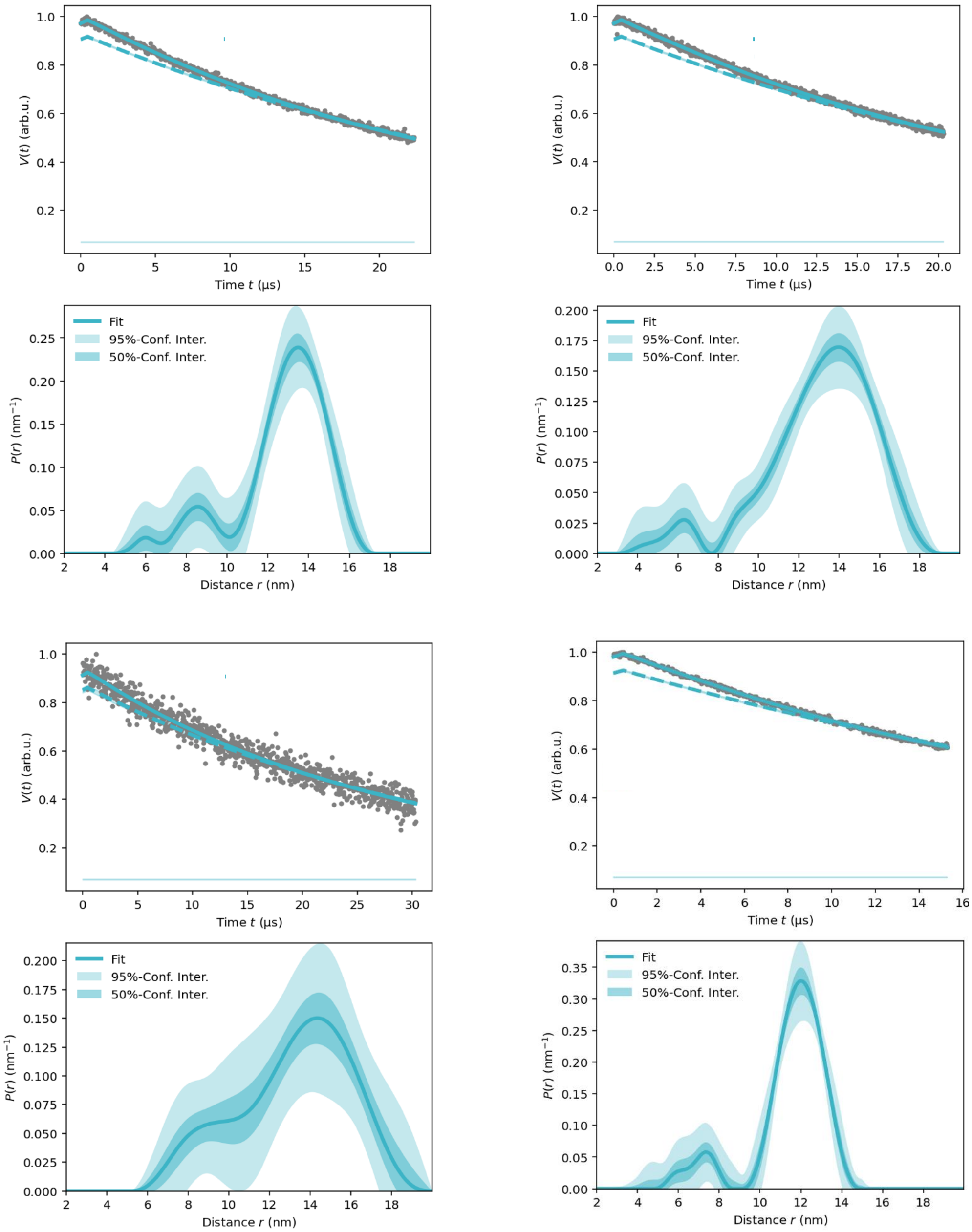

Global fit - $Fab_2(pL\text{-}E32C)_2$

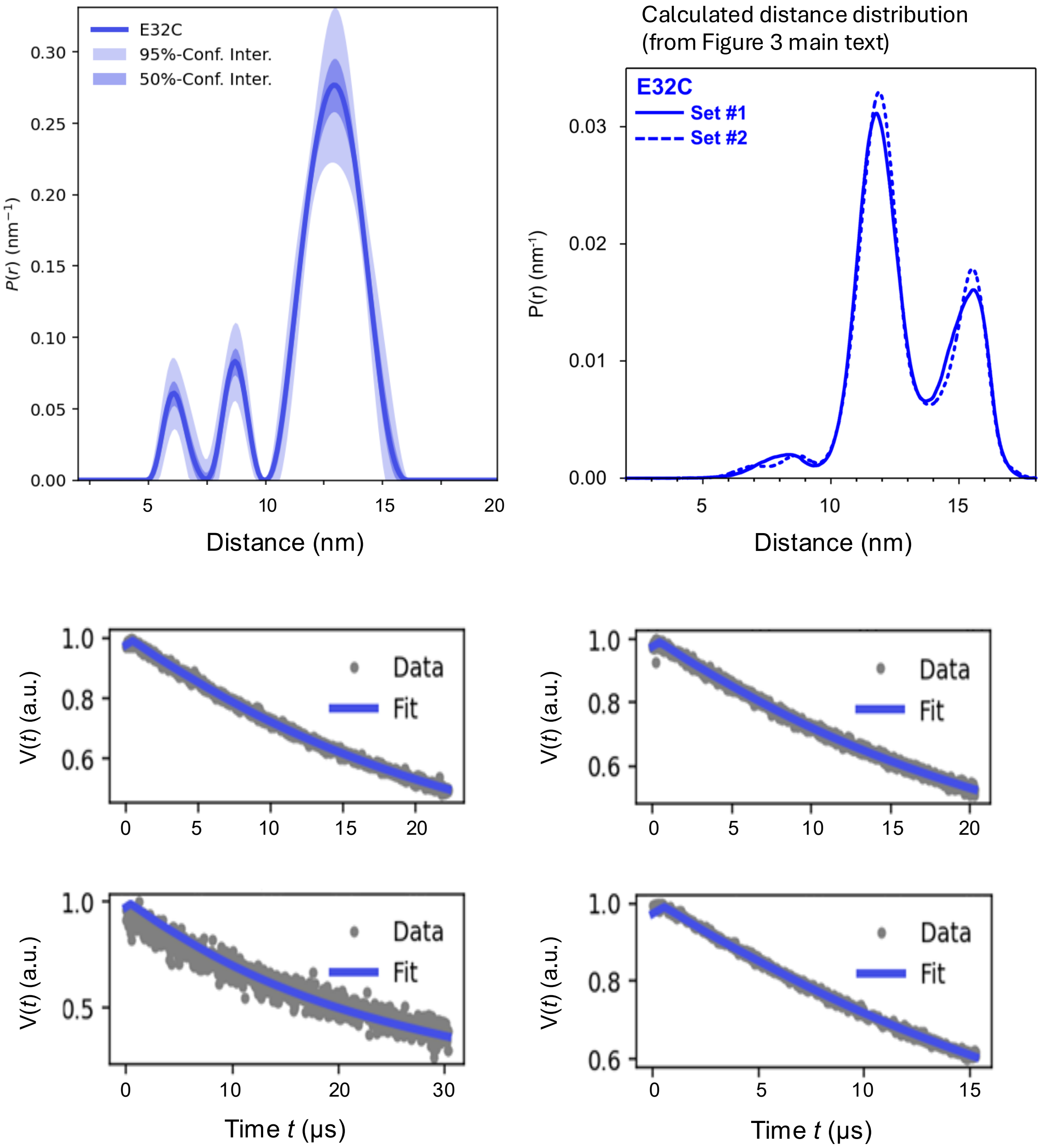

### Individual traces - $Fab_2(pL\text{-}T53C)_2$

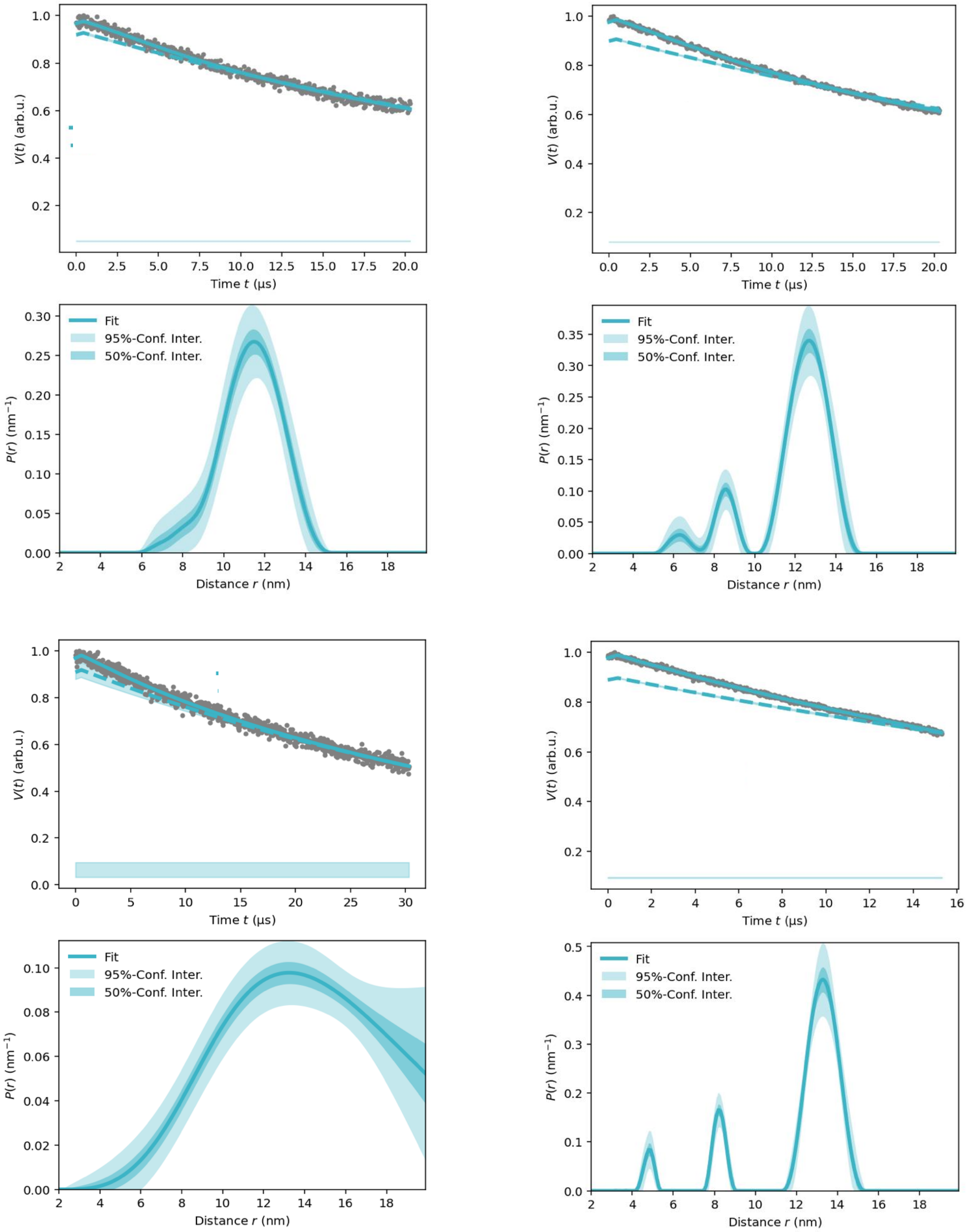

#### Global fit - $Fab_2(pL\text{-}T53C)_2$

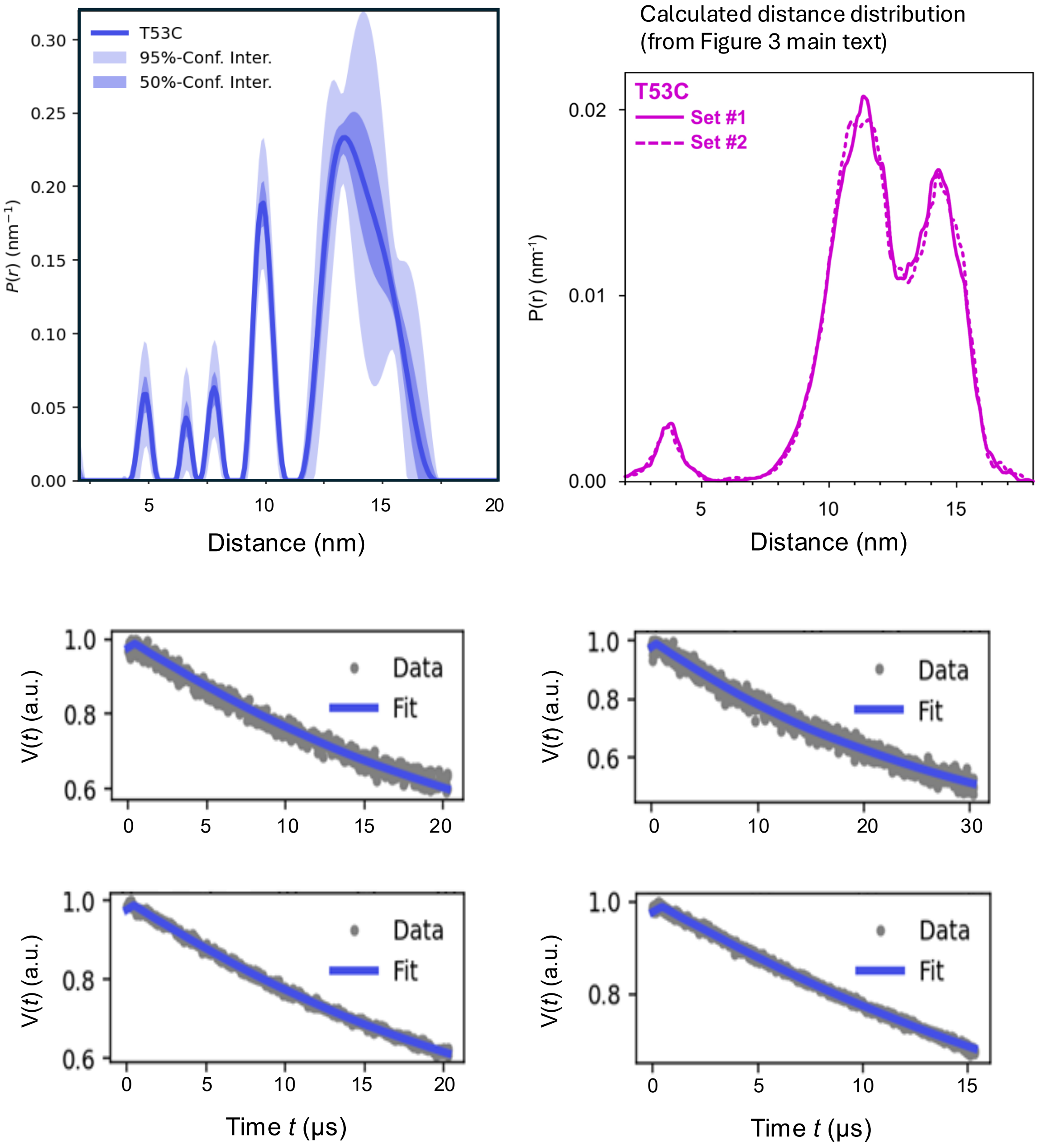


356

### Individual traces - $Fab_2(pL\text{-}A57C)_2$

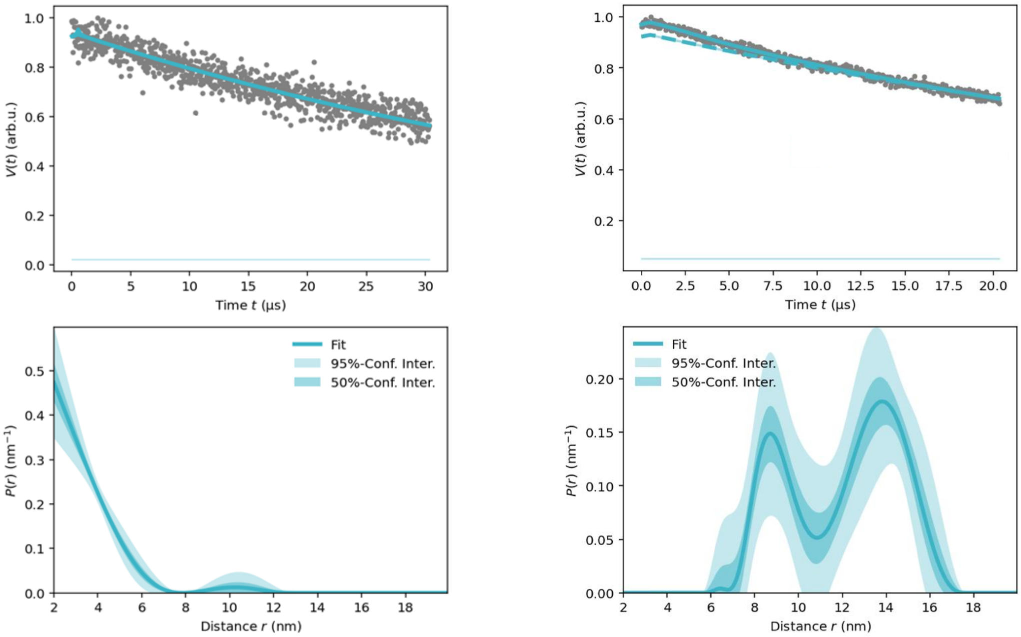

Global fit - $Fab_2(pL\text{-}A57C)_2$

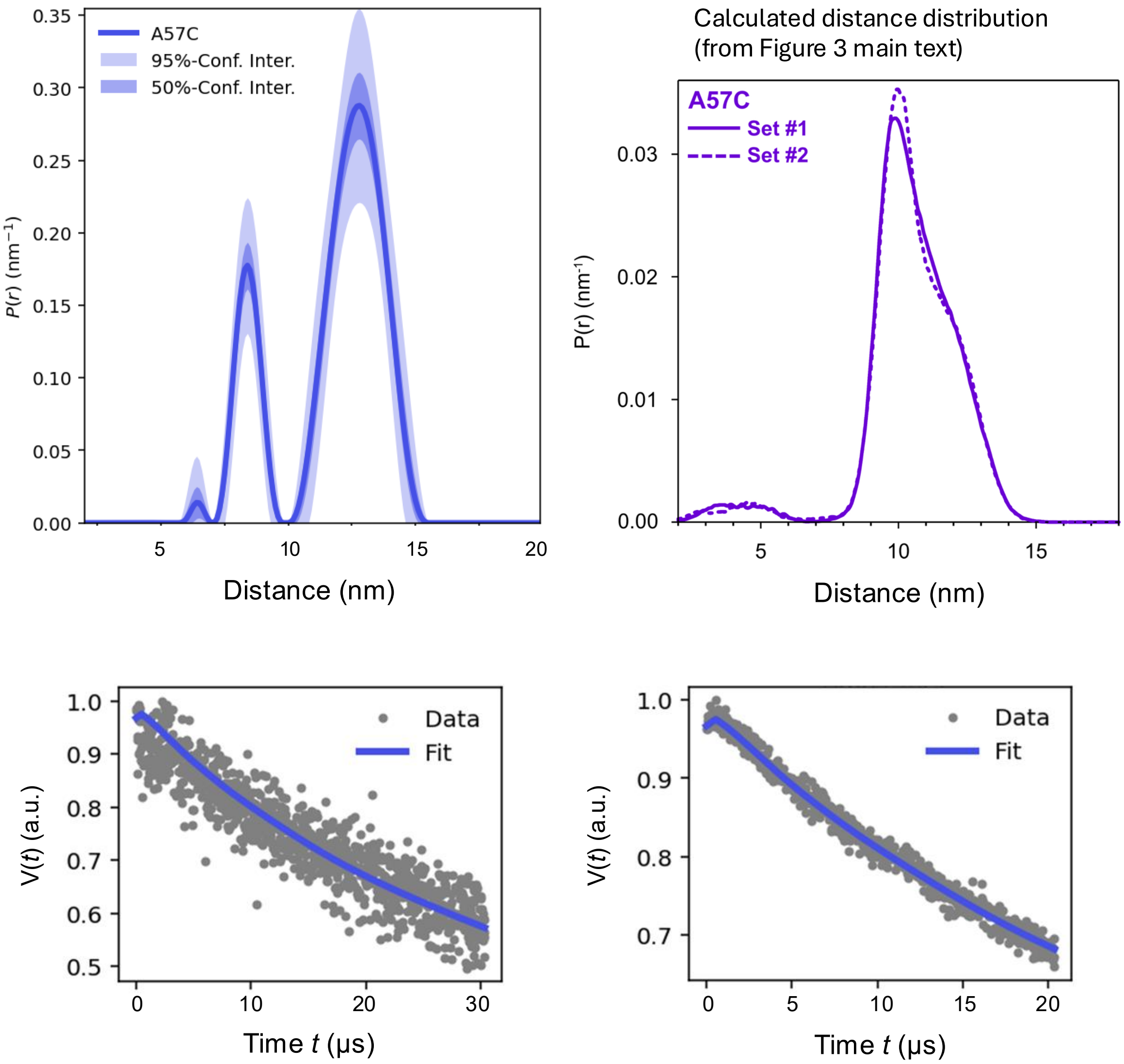


**Fig. S1** Individual and global fits of DEER data performed using DEERLab with the compactness criterion applied. A lower and upper bound on the DEER modulation depth ($\lambda_{DEER}$) that bracket the expected modulation depth was used in fitting. The expected modulation depth was calculated based on the maximum expected amplitude multiplied by the spin labeling efficiency of the pL construct for each $Fab_2(pL)_2$ complex. In panels showing the global fits, the calculated *P(r)* curves from **Fig. 3** in the main text have been included for comparison.

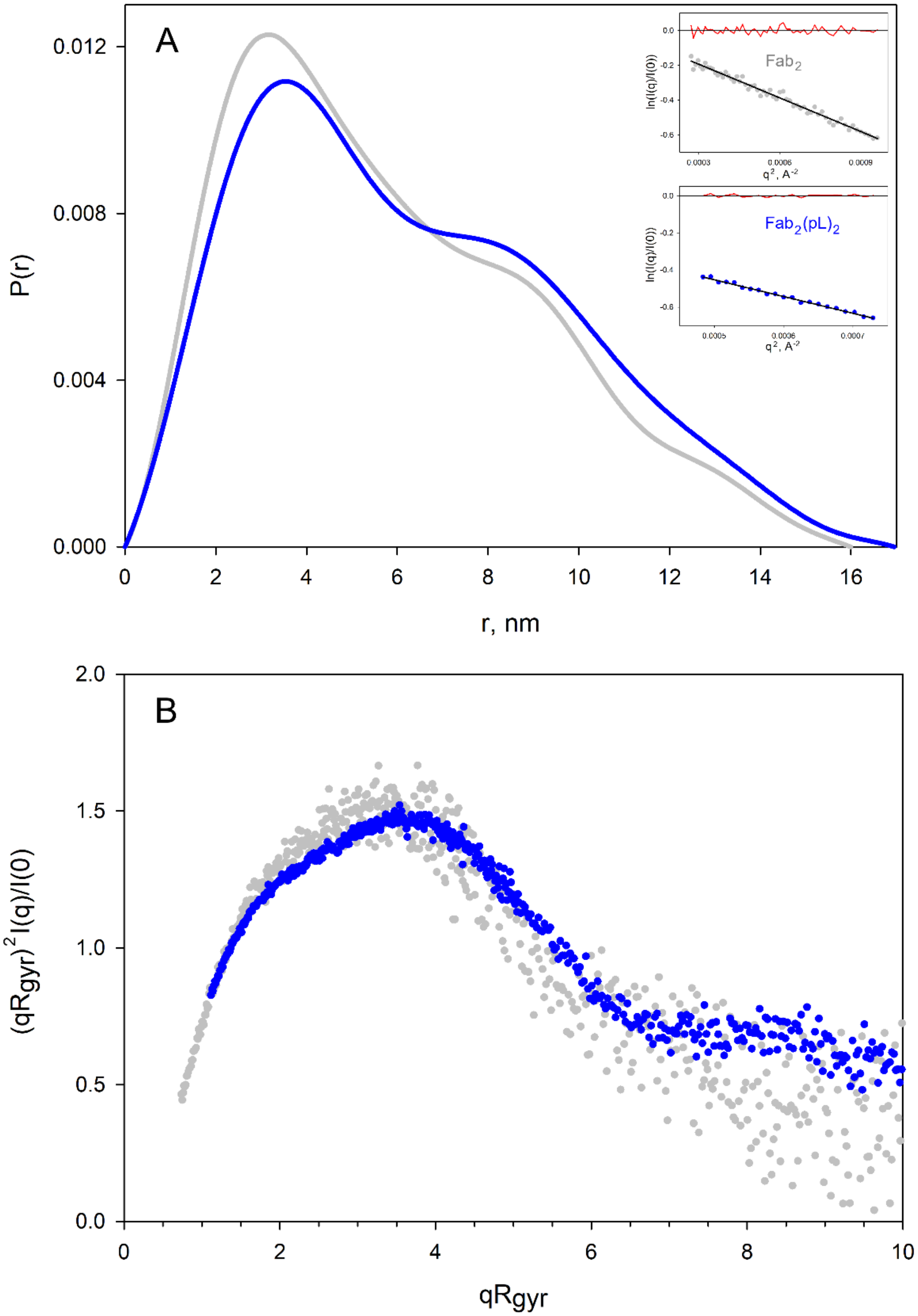


**Fig. S2.** Model-free analyses of $Fab_2$ and $Fab_2(pL)_2$ SAXS data (grey and dark blue respectively). Panel (A): *P(r)* functions calculated via ATSAS (*54*). Insets show the corresponding Guinier fits (black lines) with the residuals in red. The shapes of the *P(r)* curves suggest non-globular particles with increased separation between the two Fab domains. Panel (B): normalized Kratky plots. The absence of peak at $qR_{gyr} = 1.7$ is also consistent with non-globular nature of the scattering particle.

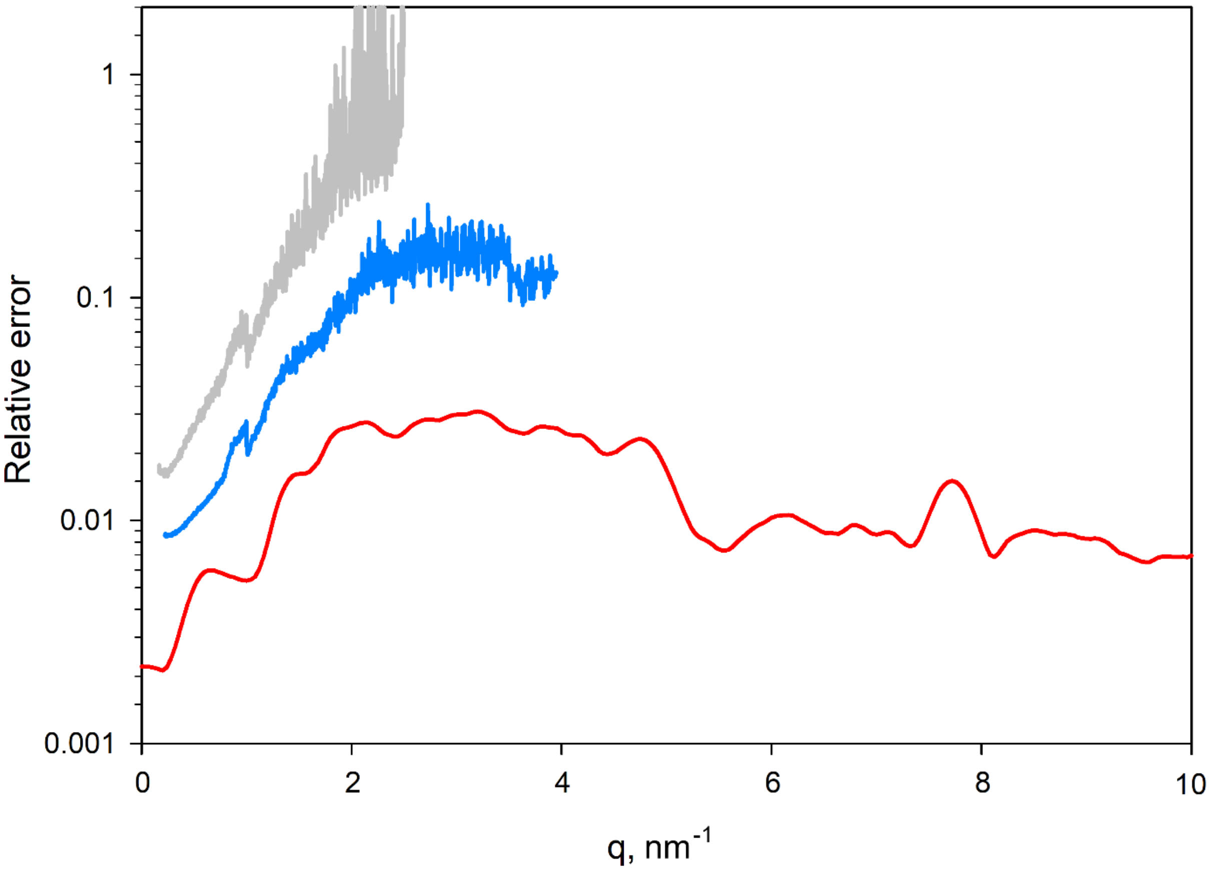


**Fig. S3.** Magnitude of the systematic error introduced by the approximate calculation of SAXS data of $Fab_2$ from inter-domain rotational and translational positioning parameters. The error is associated with the variation of the linker assumed to be fixed in our treatment and the partial double counting of the surface solvent contribution for closely spaced domain positions. Red line shows the value of $| I_{exact}(q)-I_{approximate}(q) |/ I_{exact}(q)$ averaged over 100 randomly chosen geometries of $Fab_2$, where the exact calculation corresponds to the conventional modeling of SAXS data via AXES formalism. For comparison, gray and light blue lines show relative uncertainties of fitted experimental data for $Fab_2$ and $Fab_2(pL)_2$, respectively.

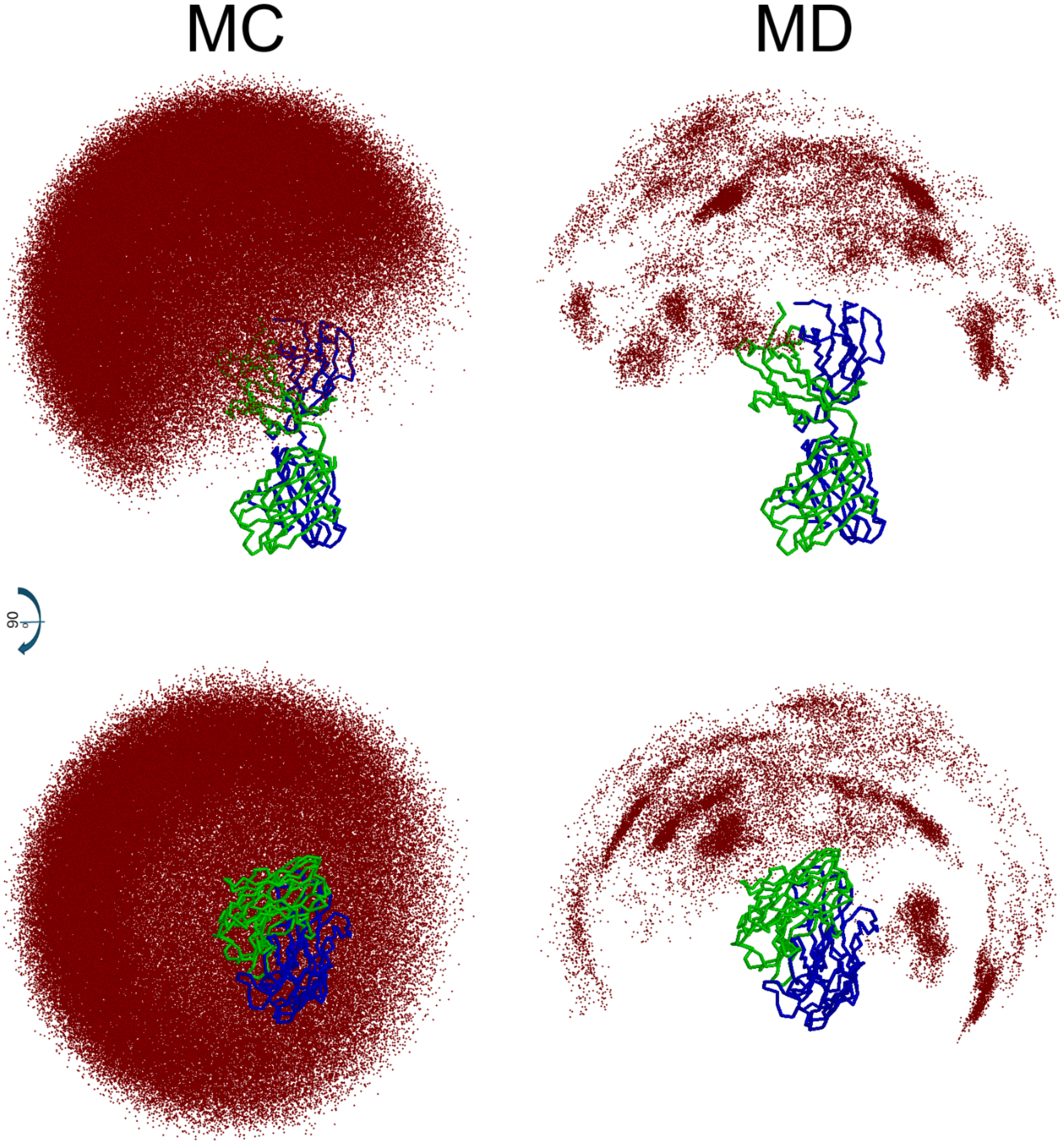


**Fig. S4.** The starting ensembles of $Fab_2$ inter-domain arrangements sampled via MC and MD procedures (left and right, respectively). The backbone of one Fab domain (Fab-1) in $Fab_2$ is shown in green and blue (light and heavy chains, respectively), centered at the origin. The positions of the centers of mass of the other Fab domain (Fab-2) in $Fab_2$ are shown as red spheres. MC and MD-generated ensembles are combined into a single set subject to the requirement that no inserted structure is closer than 0.2 nm backbone r.m.s.d. to any other structure in the ensemble.

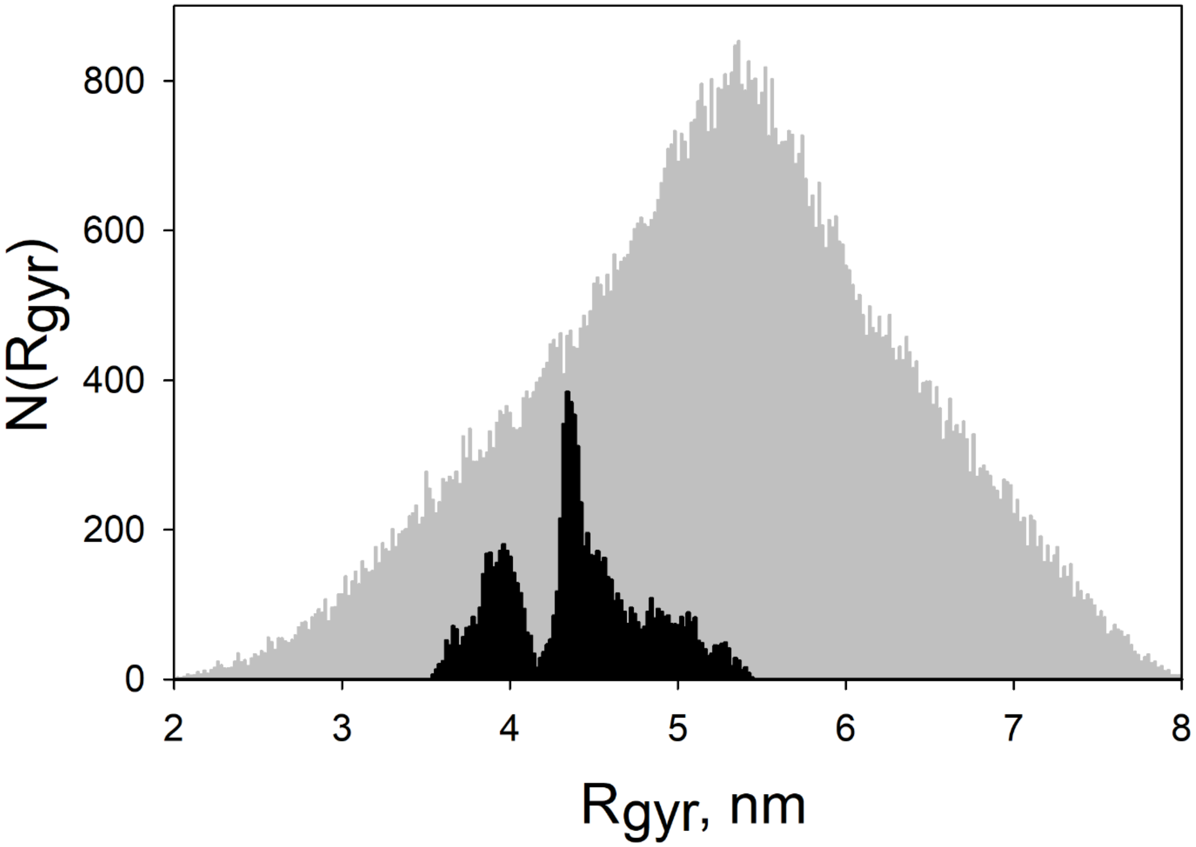


**Fig. S5.** Distributions of the gyration radii in the initial 9600-structure MD-generated ensembles (black) and the 100000-structure MC-generated ensembles (gray). Gyration radii were calculated over all atomic coordinates with mass weighting.

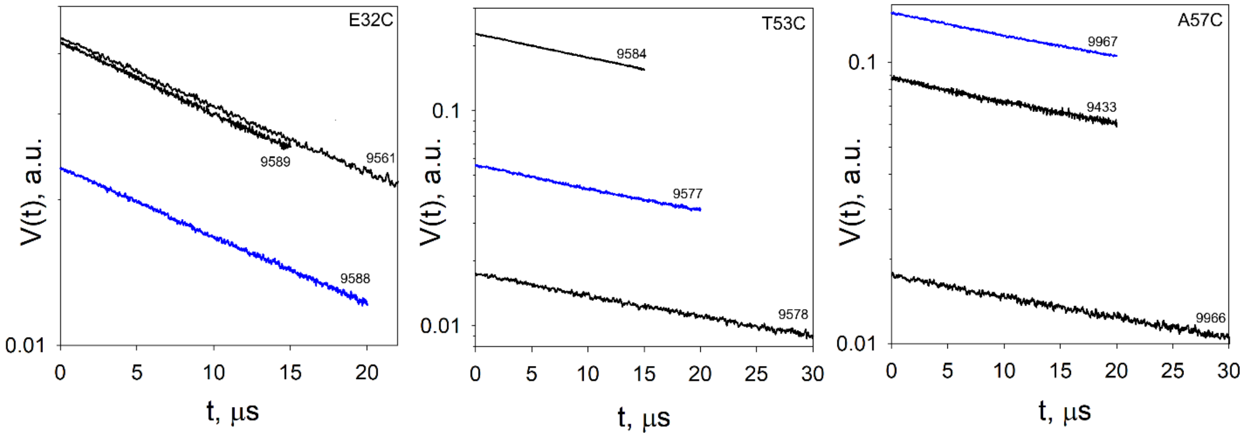


**Fig. S6.** Highest-precision DEER datasets for E32C, T53C, and A57C variants of pL in complex with $Fab_2$, labelled by their unique identifiers. Datasets in blue are the ones selected via validation trials as listed in **Table S1**.

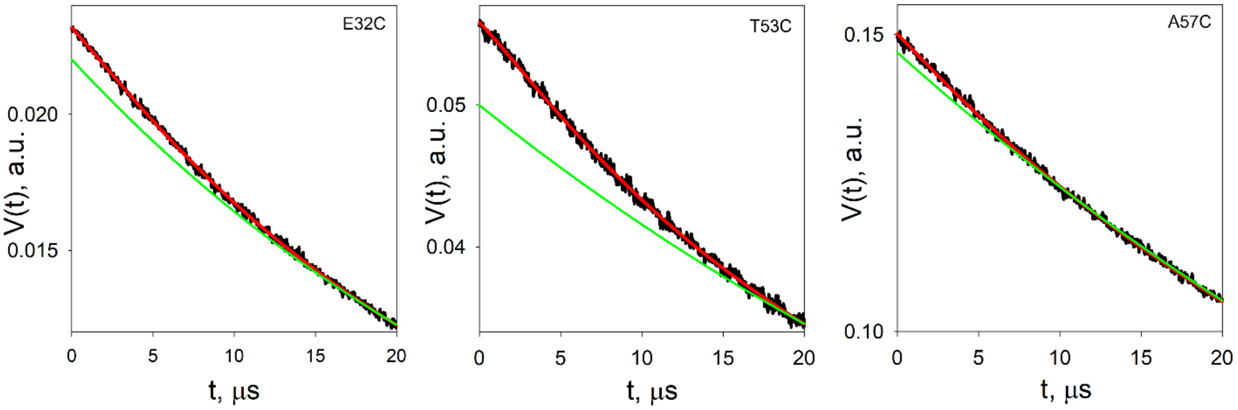


**Fig. S7.** The agreement between the experimental DEER data, shown in back, with the simulated data predicted from the starting $Fab_2$ structure ensemble (red line). Fitted background function contributions are shown in green. The presence of long-distance spin/spin distribution tails is particularly pronounced for the E32C and the T53C variants. Maximum dipolar evolution times of 20 μs are insufficient to discriminate against such long-ranged distance separations, and the fits exhibit no sizeable region of cross-over between the total signal and the background contribution, which indicates an unstable solution. Data validation quality metrics are reported in **Table S1**.

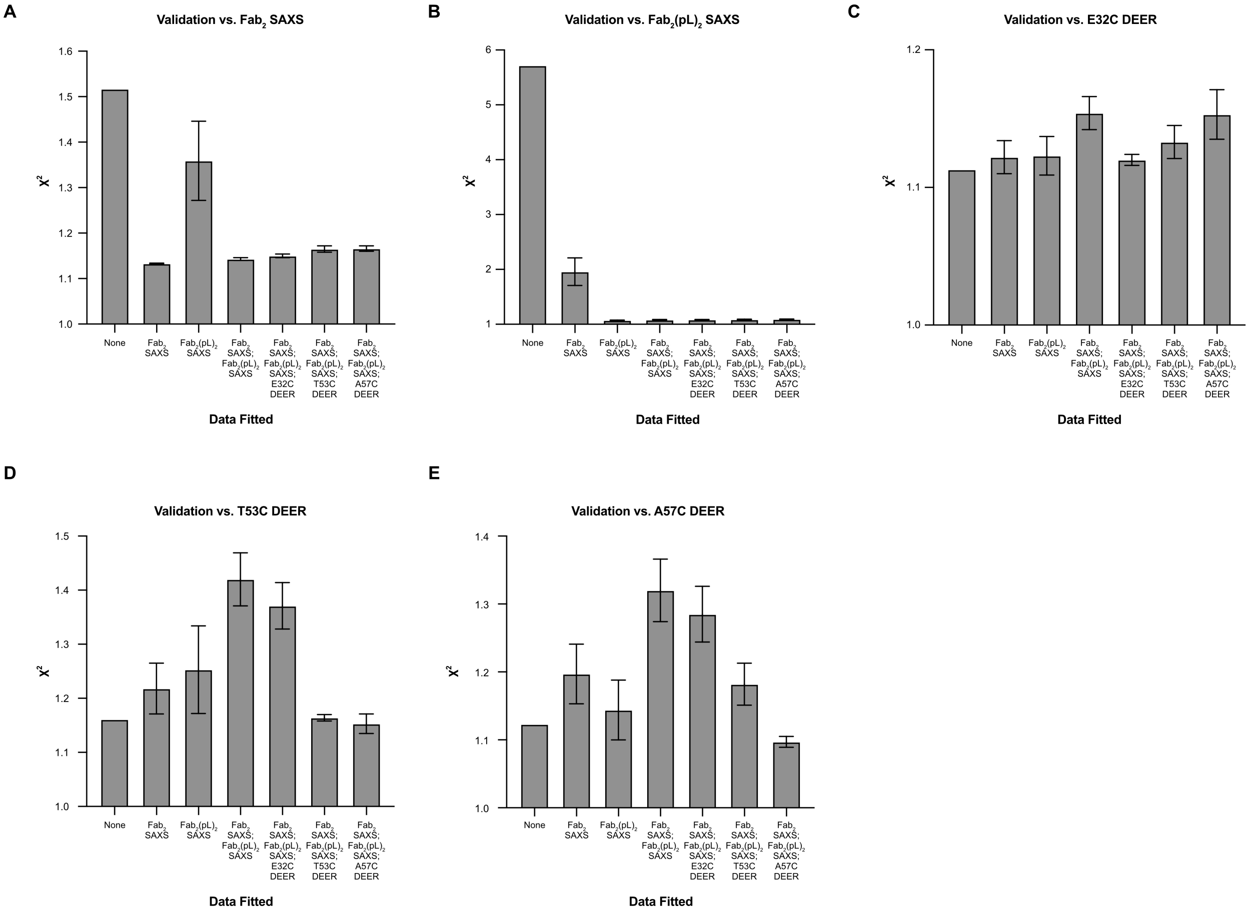


**Fig. S8** Bar plots of data validation statistics for the ensemble optimizations when subsets of SAXS and DEER table were fitted. The data fit and cross-validation statistics are provided in further detail in **Table S2.**

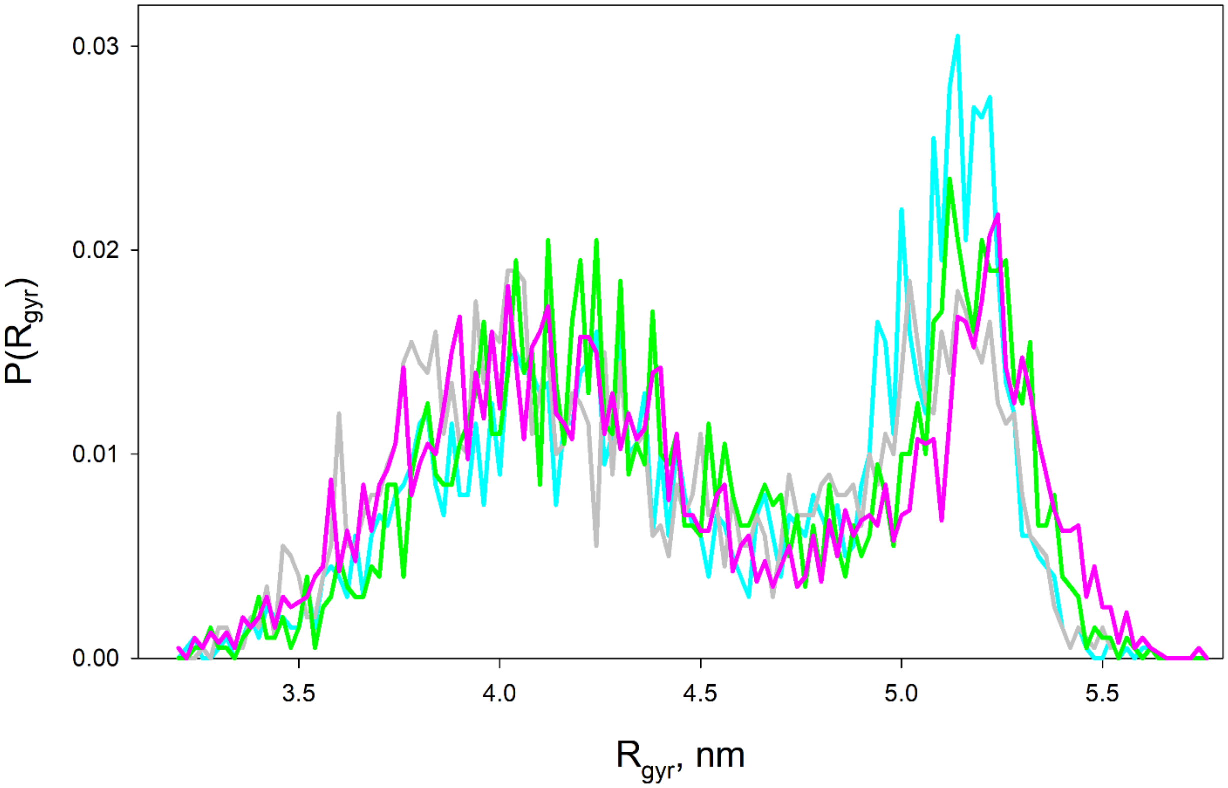


**Fig. S9.** Distributions of the gyration radii of the $Fab_2$ structures constituting the best-fitting ensembles fitted to $Fab_2$ SAXS data (cyan, 53 % compact state), $Fab_2(pL)_2$ SAXS data (grey, 62 % compact state), $Fab_2$ and $Fab_2(pL)_2$ SAXS data (green, 59 % compact state), and to all SAXS and DEER data (magenta, 62 % compact state). Compact and extended states are defined by $R_{gyr}$ = 4.68 nm separator.

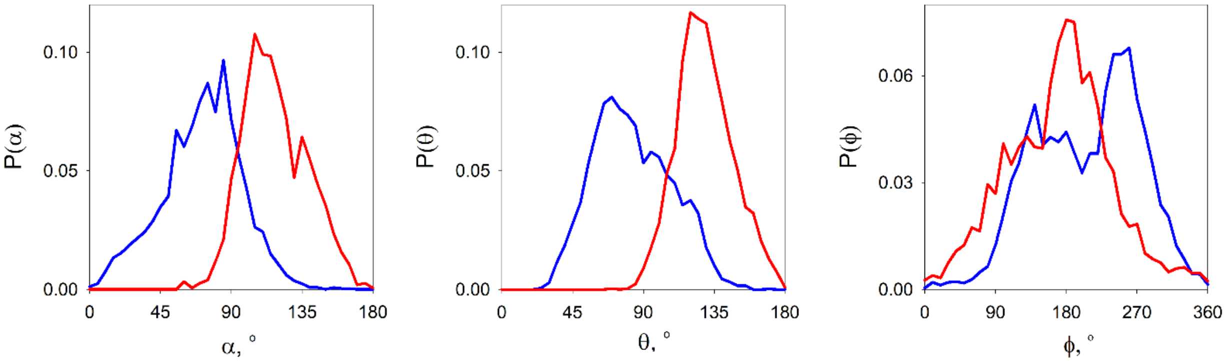


**Fig. S10.** Distributions of $Fab_2$ inter-domain variables for the structures in the ensembles best-fitting to all SAXS and DEER data. Distributions for the compact states are shown in blue and those for the extended states in red. (Left) Distribution of the $\alpha$ angle (the angle between the long axes of the two Fab domains). (Middle) Distribution of the $\theta$ angle (the elevation of the center of mass of one Fab domain in the frame of the other. (Right) Distribution of the $\phi$ angle (the azimuth of the center of mass of one Fab domain in the frame of the other). Compact and extended states are defined by $R_{gyr}$ = 4.68 nm separator.

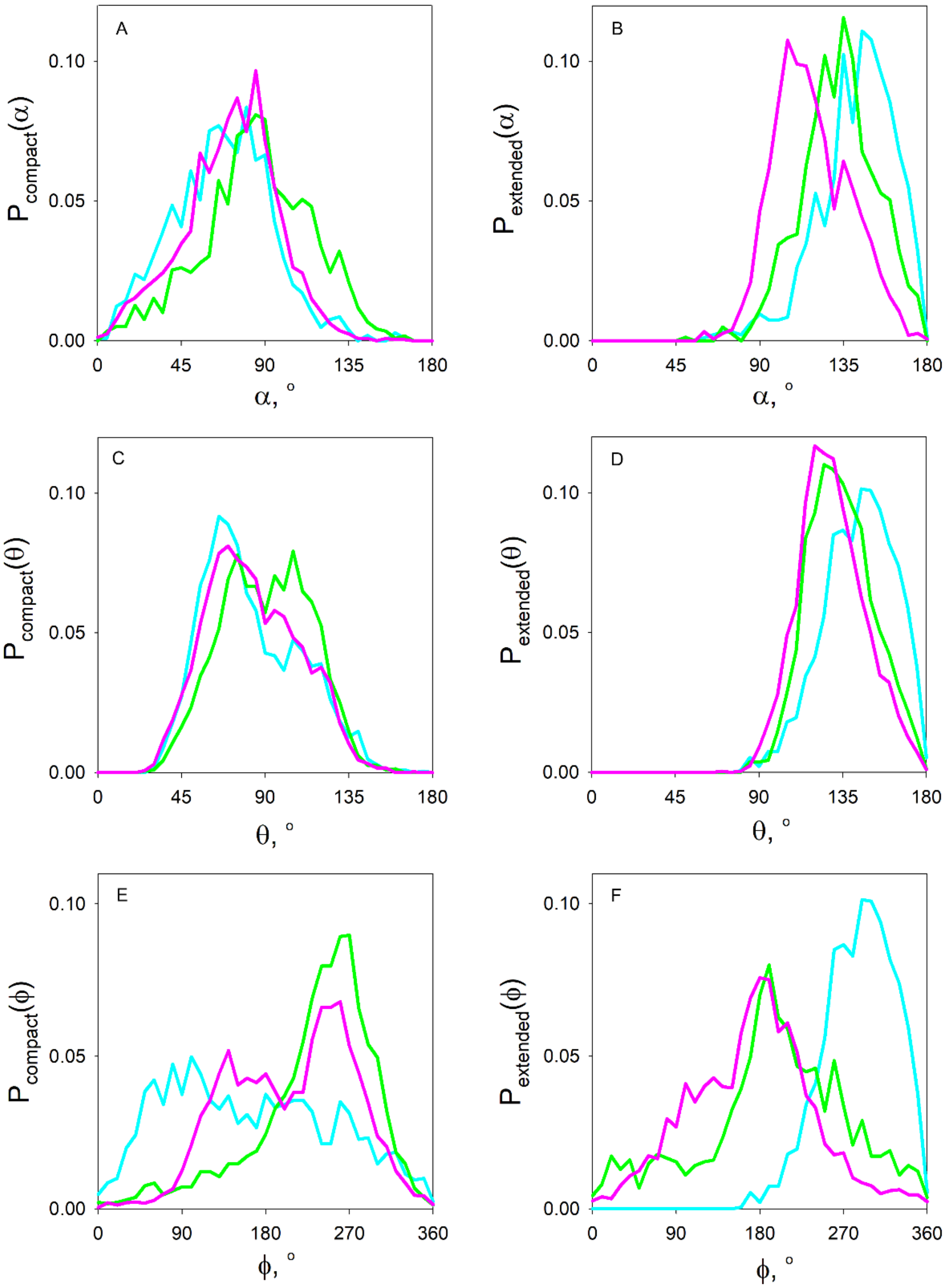


**Fig. S11.** Distributions of the $\alpha$, $\theta$ and $\phi$ angles (Main Text **Fig. 1**) of the $Fab_2$ structures constituting the best-fitting ensembles for the compact states (panels A, C, and E), and the extended states (panels B, D, and F). Distributions for the ensembles fitted to only $Fab_2$ SAXS data are shown in cyan. Distributions for the ensembles fitted to both $Fab_2$ and $Fab_2(pL)_2$ SAXS data are shown in green. Distributions for the ensembles fitted to all SAXS and DEER data ($Fab_2$ and $Fab_2(pL)_2$ SAXS data, DEER data for the E32C, T53C, and A57C variants of pL) are shown in magenta. Compact and extended states are defined by $R_{gyr}$ = 4.68 nm separator.

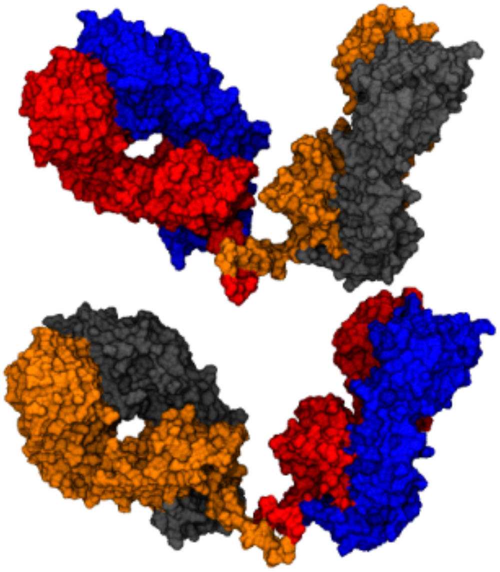

**Fig. S12.** Representative structures for cluster 1 (top) and cluster 3 (bottom) from cluster analysis. Each structure is colored by chain ID (chain A= red, chain B= orange, chain C= blue, and chain D= grey), and shows that the conformation is the same and the separation into different clusters is dependent on sequential residue numbering. The Fab domains are chemically identical and therefore indistinguishable in solution.

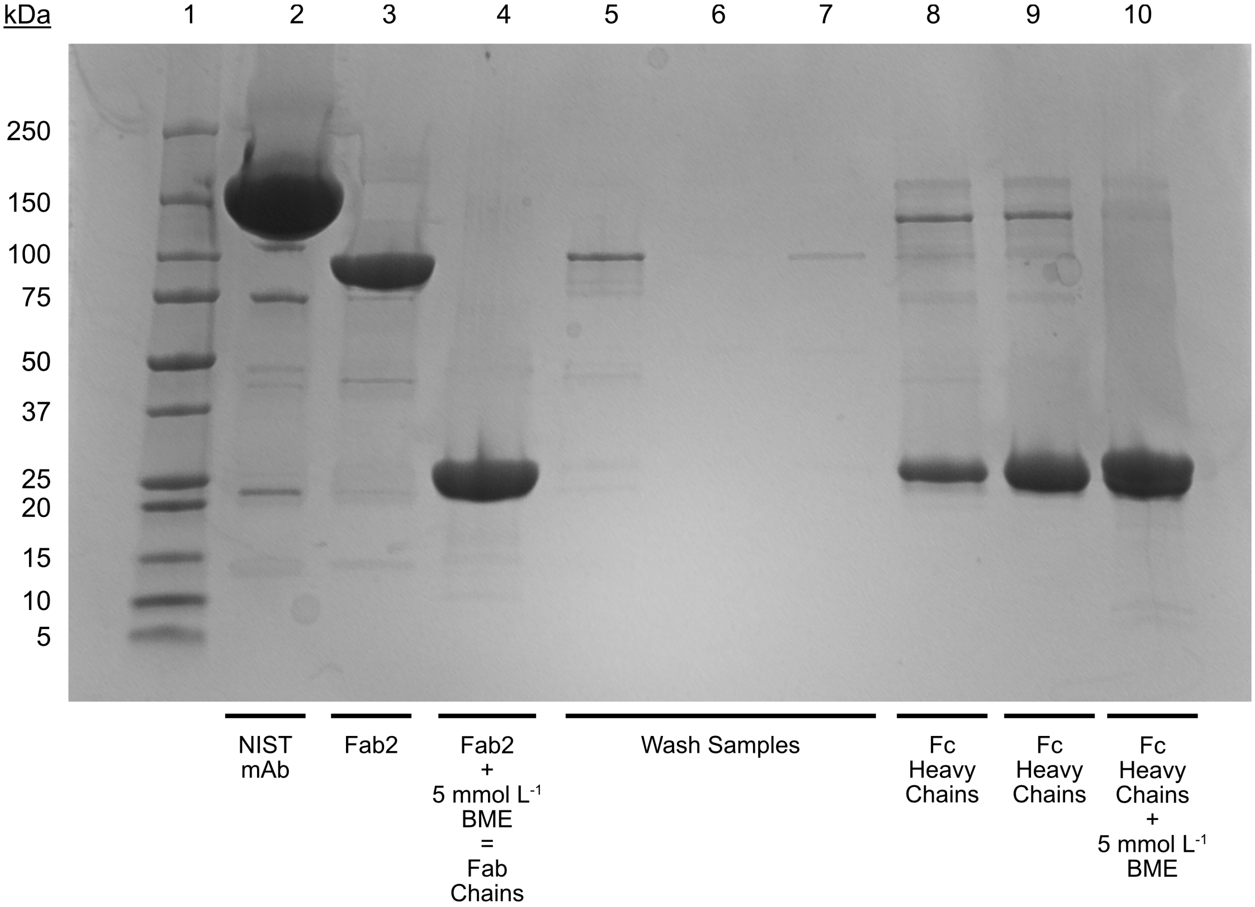


**Fig. S13.** $Fab_2$ SDS-PAGE gel. A 4 % to 20 % precast SDS-PAGE gel was used to monitor the purification of $Fab_2$ from NISTmAb via the FabRICATOR Fab2 Kit (Genovis). The gel contained the following lanes: 1) prestained protein standards’ ladder, 2) NISTmAb (reference material 8671), 3) intact $Fab_2$, 4) $Fab_2$ incubated with 5 mmol $L^{-1}$ β-mercaptoethanol (BME) = individual Fab chains, 5 – 7) wash samples to remove weakly bound proteins, 8 – 9) Fc heavy chain fragments elution, and 10) Fc heavy chain fragments incubated with 5 mmol $L^{-1}$ BME.

**Table S1.** DEER data validation statistics for the ensembles fitted to (I) $Fab_2$ and $Fab_2(pL)_2$ SAXS data, and (II) one of the DEER datasets or one of their combinations listed in the vertical column under “Dataset IDs”. Individual DEER datasets in the table are shown in **Fig. S6**. Averages and standard deviations in the table are calculated over 100 independent ensemble optimizations. $\chi^2$ values are reported with respect to all individual DEER datasets excluding those for the label of the DEER data fit. Lowest average $\chi^2$ values for each comparison set are highlighted in **bold**. DEER dataset IDs corresponding to the lowest combined $\chi^2$ for all validation trials for a given pL variant are highlighted in **bold blue**, consistent with **Fig. S6**.

| | | | Validation dataset $\chi^2$ | | | | | | | | |
|---|---|---|---|---|---|---|---|---|---|---|---|
| | Spin label site | | E32C | | | T53C | | | A57C | | |
| | | Dataset ID | 9561 | 9588 | 9589 | 9577 | 9578 | 9584 | 9433 | 9966 | 9967 |
| Fitted dataset | E32C | 9561 | N.A. | | | 1.391 ± 0.046 | 1.346 ± 0.019 | 1.271 ± 0.006 | 1.137 ± 0.007 | **1.236** ± 0.002 | 1.303 ± 0.035 |
| | | **9588** | | | | 1.371 ± 0.057 | **1.342** ± 0.023 | **1.268** ± 0.006 | **1.131** ± 0.007 | **1.236** ± 0.002 | **1.289** ± 0.037 |
| | | 9589 | | | | 1.386 ± 0.047 | 1.346 ± 0.021 | 1.270 ± 0.005 | 1.137 ± 0.008 | 1.237 ± 0.002 | 1.311 ± 0.039 |
| | | 9588 & 9589 | | | | **1.367** ± 0.052 | **1.342** ± 0.021 | **1.268** ± 0.006 | 1.133 ± 0.007 | **1.236** ± 0.002 | 1.299 ± 0.043 |
| | T53C | **9577** | **1.038** ± 0.004 | **1.137** ± 0.010 | **0.925** ± 0.006 | N.A. | | | **1.121** ± 0.002 | **1.233** ± 0.001 | **1.184** ± 0.032 |
| | | 9578 | 1.043 ± 0.006 | 1.143 ± 0.011 | 0.929 ± 0.006 | | | | 1.125 ± 0.004 | 1.234 ± 0.002 | 1.232 ± 0.035 |
| | | 9578 | 1.045 ± 0.007 | 1.146 ± 0.013 | 0.931 ± 0.007 | | | | 1.136 ± 0.008 | 1.235 ± 0.002 | 1.294 ± 0.043 |
| | | 9577 & 9578 | 1.040 ± 0.007 | 1.138 ± 0.016 | 0.926 ± 0.009 | | | | 1.123 ± 0.003 | **1.233** ± 0.001 | 1.214 ± 0.037 |
| | A57C | 9433 | **1.042** ± 0.005 | **1.142** ± 0.011 | **0.928** ± 0.006 | 1.332 ± 0.050 | 1.318 ± 0.015 | 1.268 ± 0.007 | N.A. | | |
| | | 9966 | 1.050 ± 0.007 | 1.155 ± 0.013 | 0.935 ± 0.007 | 1.395 ± 0.054 | 1.347 ± 0.027 | 1.271 ± 0.006 | | | |
| | | **9967** | 1.046 ± 0.010 | 1.155 ± 0.020 | 0.938 ± 0.013 | **1.239** ± 0.054 | **1.292** ± 0.010 | **1.263** ± 0.010 | | | |
| | | 9433 & 9967 | 1.044 ± 0.009 | 1.149 ± 0.017 | 0.933 ± 0.011 | 1.266 ± 0.042 | 1.296 ± 0.008 | 1.267 ± 0.008 | | | |

**Table S2.** Data fit and cross-validation statistics for the ensemble optimizations in which subsets of experimental SAXS and DEER data were fitted. Averages and standard deviations in the table are calculated over 100 independent ensemble optimizations. Bar plots of the data validation are highlighted in **Fig. S8.** DEER datasets are those selected according to the validation statistics in **Table S1** (9588 for E32C, 9577 for T53C, and 9967 for A57C).

| Fitted data | Fit $\chi^2$ | | | | | Validation $\chi^2$ | | | | |
| --- | --- | --- | --- | --- | --- | --- | --- | --- | --- | --- |
| | $Fab_2$ SAXS | $Fab_2(pL)_2$ SAXS | E32C DEER | T53C DEER | A57C DEER | $Fab_2$ SAXS | $Fab_2(pL)_2$ SAXS | E32C DEER | T53C DEER | A57C DEER |
| None (initial ensemble) | | | | | | 1.557 | 5.717 | 1.113 | 1.161 | 1.123 |
| $Fab_2$ SAXS | 1.133 ± 0.001 | | | | | | 1.959 ± 0.251 | 1.122 ± 0.012 | 1.218 ± 0.047 | 1.197 ± 0.044 |
| $Fab_2(pL)_2$ SAXS | | 1.074 ± 0.003 | | | | 1.359 ± 0.087 | | 1.123 ± 0.014 | 1.253 ± 0.081 | 1.144 ± 0.044 |
| $Fab_2$ SAXS, $Fab_2(pL)_2$ SAXS | 1.146 ± 0.003 | 1.080 ± 0.004 | | | | | | 1.154 ± 0.012 | 1.420 ± 0.049 | 1.320 ± 0.046 |
| $Fab_2$ SAXS, $Fab_2(pL)_2$ SAXS, E32C DEER | 1.150 ± 0.004 | 1.083 ± 0.003 | 1.120 ± 0.004 | | | | | | 1.371 ± 0.043 | 1.285 ± 0.041 |
| $Fab_2$ SAXS, $Fab_2(pL)_2$ SAXS, T53C DEER | 1.165 ± 0.007 | 1.088 ± 0.005 | | 1.164 ± 0.006 | | | | 1.133 ± 0.012 | | 1.182 ± 0.031 |
| $Fab_2$ SAXS, $Fab_2(pL)_2$ SAXS, A57C DEER | 1.166 ± 0.006 | 1.092 ± 0.005 | | | 1.097 ± 0.008 | | | 1.153 ± 0.018 | 1.245 ± 0.046 | |

**Table S3.** Results from cluster analysis on 200 20-member ensembles, sorted by increasing radius of gyration. Averages (shown in < >) and standard deviations (SD) were calculated from three different K-means clustering runs, started from three different random seeds. Line denotes compact $R_{gyr}$ vs. extended $R_{gyr}$.

| Cluster # | <% Population> | SD | <Rgyr> (nm) | SD |
| --- | --- | --- | --- | --- |
| 3 | 17.7 | 0.2 | 3.7 | 0.0 |
| 0 | 25.0 | 0.2 | 4.2 | 0.0 |
| 2 | 21.8 | 0.0 | 4.3 | 0.0 |
| 1 | 21.9 | 0.4 | 5.1 | 0.0 |
| 4 | 13.5 | 0.4 | 5.2 | 0.0 |

**Table S4.** Protein constructs’ amino acid sequences. This table summarizes the constructs used for the experiments conducted in this research study. The molecular extinction coefficient (L $mol^{-1}$ $cm^{-1}$) and the molecular weight (Da) are reported and were determined via the Expasy ProtParam Tool.*(21)*

| Protein Construct | Molar Extinction Coefficient<br>(L $mol^{-1}$ $cm^{-1}$) | Molecular Mass<br>(Da) | Amino Acid Sequence (N-Terminus → C-Terminus) |
| --- | --- | --- | --- |
| pL-LB1-1 (No Cys) | 8480 | 7648.5 | MHHHHHHEVTIKANLIFANGSTQTAEFKGTFEKATSEAFAYAATLKKDN<br>GEWTVDVADKGYTLNIKFAG |
| pL-E32C | 8480 | 7622.5 | MHHHHHHEVTIKANLIFANGSTQTAEFKGTFCKATSEAFAYAATLKKDN<br>GEWTVDVADKGYTLNIKFAG |
| pL-T53C | 8480 | 7650.5 | MHHHHHHEVTIKANLIFANGSTQTAEFKGTFEKATSEAFAYAATLKKDN<br>GEWCVDVADKGYTLNIKFAG |
| pL-A57C | 8480 | 7680.6 | MHHHHHHEVTIKANLIFANGSTQTAEFKGTFEKATSEAFAYAATLKKDN<br>GEWTVDVCDKGYTLNIKFAG |
| $Fab_2$ | 138660 | 97137.9 | DIQMTQSPSTLSASVGDRVTITCSASSRVGYMCWYQQKPGKAPKLLIYD<br>TSKLASGVPSRFSGSGSGTEFTLTISSLQPDDFATYYCFQGSGYPFTFG<br>GGTKVEIKRTVAAPSVFIFPPSDEQLKSGTASVVCLLNNFYPREAKVQW<br>KVDNALQSGNSQESVTEQDSKDSTYSLSSTLTLSKADYEKCKVYACEV<br>TCQGLSSPVTKSFNRGECQVTLRESGPALVKPTQTLTLTCTFSGFSLST<br>AGMSVGWIRQPPGKALEWLADIWWDDKKCYNPSLKDRLTISKDTSKNQ<br>VVLKVTNMDPADTATYYCARDMIFNFYFDVWGQGTTVTVSSASTKGPS<br>VFPLAPSSKSTSGGTAALGCLVKDYFPEPVTVSWNSGALTSGVCTFPA<br>VLQSSGLYSLSSVVTVPSSSLGTQTYICNVNCKPSNTKVDKRVEPKSCD<br>KTCTCPPCPAPELLGQVTLRESGPALVKPTQTLTLTCTFSGFSLSTAGM<br>SVGWIRQPPGKALEWLADIWWDDKKCYNPSLKDRLTISKDTSKNQVVL<br>KVTNMDPADTATYYCARDMIFNFYFDVWGQGTTVTVSSASTKGPSVFP<br>LAPSSKSTSGGTAALGCLVKDYFPEPVTVSWNSGALTSGVCTFPAVLQ<br>SSGLYSLSSVVTVPSSSLGTQTYICNVNCKPSNTKVDKRVEPKSCDKTC<br>TCPPCPAPELLGDIQMTQSPSTLSASVGDRVTITCSASSRVGYMCWYQ<br>QKPGKAPKLLIYDTSKLASGVPSRFSGSGSGTEFTLTISSLQPDDFATYY<br>CFQGSGYPFTFGGGTKVEIKRTVAAPSVFIFPPSDEQLKSGTASVVCLL<br>NNFYPREAKVQWKVDNALQSGNSQESVTEQDSKDSTYSLSSTLTLSKA<br>DYEKCKVYACEVTCQGLSSPVTKSFNRGEC |
| NISTmAb | 211480 | 145416.1 | QVTLRESGPALVKPTQTLTLTCTFSGFSLSTAGMSVGWIRQPPGKALE<br>WLADIWWDDKKHYNPSLKDRLTISKDTSKNQVVLKVTNMDPADTATYY<br>CARDMIFNFYFDVWGQGTTVTVSSASTKGPSVFPLAPSSKSTSGGTAA<br>LGCLVKDYFPEPVTVSWNSGALTSGVHTFPAVLQSSGLYSLSSVVTVPS<br>SSLGTQTYICNVNHKPSNTKVDKRVEPKSCDKTHTCPPCPAPELLGGP<br>SVFLFPPKPKDTLMISRTPEVTCVVVDVSHEDPEVKFNWYVDGVEVHN<br>AKTKPREEQYNSTYRVVSVLTVLHQDWLNGKEYKCKVSNKALPAPIEKT<br>ISKAKGQPREPQVYTLPPSREEMTKNQVSLTCLVKGFYPSDIAVEWESN<br>GQPENNYKTTPPVLDSDGSFFLYSKLTVDKSRWQQGNVFSCSVMHEA<br>LHNHYTQKSLSLSPGKQVTLRESGPALVKPTQTLTLTCTFSGFSLSTAG<br>MSVGWIRQPPGKALEWLADIWWDDKKHYNPSLKDRLTISKDTSKNQVV<br>LKVTNMDPADTATYYCARDMIFNFYFDVWGQGTTVTVSSASTKGPSVF<br>PLAPSSKSTSGGTAALGCLVKDYFPEPVTVSWNSGALTSGVHTFPAVL<br>QSSGLYSLSSVVTVPSSSLGTQTYICNVNHKPSNTKVDKRVEPKSCDKT<br>HTCPPCPAPELLGGPSVFLFPPKPKDTLMISRTPEVTCVVVDVSHEDPE<br>VKFNWYVDGVEVHNAKTKPREEQYNSTYRVVSVLTVLHQDWLNGKEY<br>KCKVSNKALPAPIEKTISKAKGQPREPQVYTLPPSREEMTKNQVSLTCL<br>VKGFYPSDIAVEWESNGQPENNYKTTPPVLDSDGSFFLYSKLTVDKSR |

| | | | |
|---|---|---|---|
| | | | WQQGNVFSCSVMHEALHNHYTQKSLSLSPGKDIQMTQSPSTLSASVG<br>DRVTITCSASSRVGYMHWYQQKPGKAPKLLIYDTSKLASGVPSRFSGS<br>GSGTEFTLTISSLQPDDFATYYCFQGSGYPFTFGGGTKVEIKRTVAAPS<br>VFIFPPSDEQLKSGTASVVCLLNNFYPREAKVQWKVDNALQSGNSQES<br>VTEQDSKDSTYSLSSTLTLSKADYEKHKVYACEVTHQGLSSPVTKSFNR<br>GECDIQMTQSPSTLSASVGDRVTITCSASSRVGYMHWYQQKPGKAPKL<br>LIYDTSKLASGVPSRFSGSGSGTEFTLTISSLQPDDFATYYCFQGSGYPF<br>TFGGGTKVEIKRTVAAPSVFIFPPSDEQLKSGTASVVCLLNNFYPREAKV<br>QWKVDNALQSGNSQESVTEQDSKDSTYSLSSTLTLSKADYEKHKVYAC<br>EVTHQGLSSPVTKSFNRGEC |

#### Reference for Supplemental Material


25. E. Gasteiger, C. Hoogland, A. Gattiker, S. e. Duvaud, M. R. Wilkins, R. D. Appel, A. Bairoch, *Protein Identification and Analysis Tools on the ExPASy Server.* (2005), pp. 571–607.
26. A. Band, M. P. Donohue, B. Epel, S. Madhu, V. A. Szalai, Integration of a versatile bridge concept in a 34 GHz pulsed/CW EPR spectrometer. *J Magn Reson* **288**, 28–36 (2018).
27. M. Pannier, S. Veit, A. Godt, G. Jeschke, H. W. Spiess, Dead-time free measurement of dipole-dipole interactions between electron spins. 2000. *J Magn Reson* **213**, 316–325 (2011).
28. A. Siddiqua, Y. Luo, V. Meyer, M. A. Swanson, X. Yu, G. Wei, J. Zheng, G. R. Eaton, B. Ma, R. Nussinov, S. S. Eaton, M. Margittai, Conformational Basis for Asymmetric Seeding Barrier in Filaments of Three- and Four-Repeat Tau. *Journal of the American Chemical Society* **134**, 10271–10278 (2012).
29. M. Pannier, S. Veit, A. Godt, G. Jeschke, H. W. Spiess, Dead-Time Free Measurement of Dipole–Dipole Interactions between Electron Spins. *Journal of Magnetic Resonance* **142**, 331–340 (2000).
30. C. E. Tait, S. Stoll, Coherent pump pulses in Double Electron Electron Resonance spectroscopy. *Physical Chemistry Chemical Physics* **18**, 18470–18485 (2016).
31. L. Fábregas-Ibáñez, M. H. Tessmer, G. Jeschke, S. Stoll, Dipolar pathways in dipolar EPR spectroscopy. *Phys Chem Chem Phys* **24**, 2504–2520 (2022).
32. L. Fábregas Ibáñez, G. Jeschke, Optimal background treatment in dipolar spectroscopy. *Physical Chemistry Chemical Physics* **22**, 1855–1868 (2020).
33. S. Brandon, A. H. Beth, E. J. Hustedt, The global analysis of DEER data. *J Magn Reson* **218**, 93–104 (2012).
34. T. Schmidt, J. Jeon, W.-M. Yau, C. D. Schwieters, R. Tycko, G. M. Clore, Time-resolved DEER EPR and solid-state NMR afford kinetic and structural elucidation of substrate binding to $Ca^{2+}$-ligated calmodulin. *Proceedings of the National Academy of Sciences* **119**, e2122308119 (2022).
35. L. Fábregas Ibáñez, G. Jeschke, S. Stoll, DeerLab: a comprehensive software package for analyzing dipolar electron paramagnetic resonance spectroscopy data. *Magn Reson (Gott)* **1**, 209–224 (2020).

36. E. B. Saff, A. B. J. Kuijlaars, Distributing many points on a sphere. *The Mathematical Intelligencer* **19**, 5–11 (1997).

37. G. Jeschke, DEER distance measurements on proteins. *Annu Rev Phys Chem* **63**, 419–446 (2012).

38. C. Bergonzo, D. T. Gallagher, Atomic Model Structure of the NIST Monoclonal Antibody (NISTmAb) Reference Material. *J Res Natl Inst Stand Technol* **126**, 126012 (2021).

39. J. A. Maier, C. Martinez, K. Kasavajhala, L. Wickstrom, K. E. Hauser, C. Simmerling, ff14SB: Improving the Accuracy of Protein Side Chain and Backbone Parameters from ff99SB. *Journal of Chemical Theory and Computation* **11**, 3696–3713 (2015).

40. H. J. C. Berendsen, J. R. Grigera, T. P. Straatsma, The missing term in effective pair potentials. *The Journal of Physical Chemistry* **91**, 6269–6271 (1987).

41. I. S. Joung, T. E. Cheatham, III, Determination of Alkali and Halide Monovalent Ion Parameters for Use in Explicitly Solvated Biomolecular Simulations. *The Journal of Physical Chemistry B* **112**, 9020–9041 (2008).

42. D. R. Roe, B. R. Brooks, A protocol for preparing explicitly solvated systems for stable molecular dynamics simulations. *The Journal of Chemical Physics* **153**, (2020).

43. D. A. Case, H. M. Aktulga, K. Belfon, D. S. Cerutti, G. A. Cisneros, V. W. D. Cruzeiro, N. Forouzesh, T. J. Giese, A. W. Götz, H. Gohlke, S. Izadi, K. Kasavajhala, M. C. Kaymak, E. King, T. Kurtzman, T.-S. Lee, P. Li, J. Liu, T. Luchko, R. Luo, M. Manathunga, M. R. Machado, H. M. Nguyen, K. A. O’Hearn, A. V. Onufriev, F. Pan, S. Pantano, R. Qi, A. Rahnamoun, A. Risheh, S. Schott-Verdugo, A. Shajan, J. Swails, J. Wang, H. Wei, X. Wu, Y. Wu, S. Zhang, S. Zhao, Q. Zhu, T. E. Cheatham, III, D. R. Roe, A. Roitberg, C. Simmerling, D. M. York, M. C. Nagan, K. M. Merz, Jr., AmberTools. *Journal of Chemical Information and Modeling* **63**, 6183–6191 (2023).

44. R. Salomon-Ferrer, A. W. Götz, D. Poole, S. Le Grand, R. C. Walker, Routine Microsecond Molecular Dynamics Simulations with AMBER on GPUs. 2. Explicit Solvent Particle Mesh Ewald. *Journal of Chemical Theory and Computation* **9**, 3878–3888 (2013).

45. C. W. Hopkins, S. Le Grand, R. C. Walker, A. E. Roitberg, Long-Time-Step Molecular Dynamics through Hydrogen Mass Repartitioning. *Journal of Chemical Theory and Computation* **11**, 1864–1874 (2015).

46. J.-P. Ryckaert, G. Ciccotti, H. J. C. Berendsen, Numerical integration of the cartesian equations of motion of a system with constraints: molecular dynamics of n-alkanes. *Journal of Computational Physics* **23**, 327–341 (1977).

47. R. Zwanzig, Nonlinear generalized Langevin equations. *Journal of Statistical Physics* **9**, 215–220 (1973).

48. D. J. Sindhikara, S. Kim, A. F. Voter, A. E. Roitberg, Bad Seeds Sprout Perilous Dynamics: Stochastic Thermostat Induced Trajectory Synchronization in Biomolecules. *Journal of Chemical Theory and Computation* **5**, 1624–1631 (2009).

49. T. Darden, D. York, L. Pedersen, Particle mesh Ewald: An N·log(N) method for Ewald sums in large systems. *The Journal of Chemical Physics* **98**, 10089–10092 (1993).

50. D. R. Roe, T. E. Cheatham, III, PTRAJ and CPPTRAJ: Software for Processing and Analysis of Molecular Dynamics Trajectory Data. *Journal of Chemical Theory and Computation* **9**, 3084–3095 (2013).

51. W. Humphrey, A. Dalke, K. Schulten, VMD: visual molecular dynamics. *J Mol Graph* **14**, 33–38, 27–38 (1996).

52. D. T. Gallagher, I. Karageorgos, J. W. Hudgens, C. V. Galvin, Data on crystal organization in the structure of the Fab fragment from the NIST reference antibody, RM 8671. *Data Brief* **16**, 29–36 (2018).

53. A. Grishaev, A. Bax, An Empirical Backbone−Backbone Hydrogen-Bonding Potential in Proteins and Its Applications to NMR Structure Refinement and Validation. *Journal of the American Chemical Society* **126**, 7281–7292 (2004).

54. K. Manalastas-Cantos, P. V. Konarev, N. R. Hajizadeh, A. G. Kikhney, M. V. Petoukhov, D. S. Molodenskiy, A. Panjkovich, H. D. T. Mertens, A. Gruzinov, C. Borges, C. M. Jeffries, D. I. Svergun, D. Franke, ATSAS 3.0: expanded functionality and new tools for small-angle scattering data analysis. *J Appl Crystallogr* **54**, 343–355 (2021).
